# Pretrained protein representations encode signals of structural model quality

**DOI:** 10.64898/2026.12.19.775475

**Authors:** Qihang Zhen, Jun Liu, Lei Xie, Haodong Wang, Bo Li, Guijun Zhang, Yang Zhang

## Abstract

Accurate assessment of predicted protein structures is essential for distinguishing reliable models from structural errors, yet it remains unclear how structural quality is encoded in the representations learned by pretrained protein models. Here, we systematically investigate residue-level representations from six pretrained models spanning sequence-only, structure-aware, inverse-folding, structure-conditioned and multimodal paradigms. We find that structural quality is systematically reflected in the representation spaces of structure-dependent models, but this sensitivity does not necessarily translate into direct predictive utility. Among the evaluated frozen representations, SaProt shows the strongest overall standalone performance on CASP16, outperforming the DeepAccNet baseline in both residue-level lDDT and global TM-score prediction using only a lightweight prediction head. Integrating pretrained representations into DeepAccNet yields task- and representation-dependent benefits but does not consistently outperform the corresponding standalone predictors. Together, these findings distinguish representation-space sensitivity, direct quality decodability and the predictive benefits of representation augmentation, highlighting how the downstream utility of pretrained protein representations varies with structural model quality, prediction objectives and feature-integration strategies.

## Introduction

Accurate assessment of predicted protein structures remains a central challenge in computational structural biology. Deep-learning approaches, exemplified by AlphaFold2, RoseTTAFold and AlphaFold3, have substantially advanced protein structure prediction^1–3^. Nevertheless, prediction errors persist, particularly in flexible, disordered or poorly constrained regions, and modern structure-prediction and design pipelines often generate multiple candidate conformations with varying levels of accuracy^4–9^. Reliable protein model quality assessment (MQA), also referred to as estimation of model accuracy (EMA), is therefore essential for ranking candidate structures and identifying unreliable regions when an experimentally determined reference structure is unavailable^9–11^.

MQA methods have progressed from physics-based energy functions, statistical potentials and stereochemical criteria to increasingly sophisticated machine-learning and deep-learning approaches. Early methods evaluated whether candidate structures satisfied general energetic, packing and structural constraints^12–17^, whereas later approaches incorporated sequence profiles, evolutionary information, predicted structural properties, inter-residue contacts and local structural descriptors^18–25^. More recent deep-learning methods learn quality-related patterns from residue-level features, pairwise distances and orientations, local atomic environments and three-dimensional geometry^26–32^. DeepAccNet, for example, combines local atomic environments with residue- and pair-level structural features to estimate local accuracy and inter-residue distance errors^29^, whereas DeepUMQA introduced ultrafast shape-recognition descriptors^30^, with subsequent developments incorporating co-evolutionary and template information^31^ and extending the framework to more comprehensive model-quality assessment^33^. Despite this progress, single-model assessment remains challenging because structural quality reflects multiple sources of information, including local geometry, long-range structural consistency and compatibility between a protein sequence and its proposed conformation.

Pretrained protein models provide a complementary perspective on this problem. Large-scale sequence language models such as ESM learn contextual, evolutionary and structural regularities directly from protein sequences^34–36^. Structure-aware models such as ProstT5 and SaProt incorporate structural states into protein representation learning^37, 38^, whereas inverse-folding and structure-conditioned models such as ESM-IF1 and ProteinMPNN learn relationships between amino-acid identity and backbone geometry^39, 40^. More recently, multimodal models such as ESM3 jointly represent multiple protein modalities within a shared generative framework^41^. Representations learned by these models have proved useful across diverse downstream applications, including function prediction, mutational-effect estimation, structure prediction, protein design and protein-protein interaction modelling^34, 36, 39, 41–44^. Pretrained representations have also begun to be incorporated into individual protein- and complex-quality assessment methods^45, 46^. However, it remains unclear whether different representation paradigms encode model-quality information to comparable degrees, whether this information is directly accessible from frozen residue representations, and whether incorporating these representations into established MQA frameworks provides additional predictive benefits.

Here we investigate how structural model quality is encoded and exploited across six pretrained protein models—ESM2, ProstT5, SaProt, ProteinMPNN, ESM-IF1 and ESM3—spanning sequence-only, structure-aware, inverse-folding, structure-conditioned and multimodal paradigms. Rather than developing another task-specific MQA architecture, we use a unified evaluation framework to separate three properties of pretrained representations. First, we ask whether structural quality is reflected in representation space by quantifying native–decoy changes in structure-dependent representations. Second, we test how directly residue-level quality can be decoded from frozen representations using a common lightweight predictor. Third, we evaluate the incremental predictive value of pretrained representations when integrated into DeepAccNet, an established MQA framework incorporating conventional structural features. This design distinguishes representation-space sensitivity, direct quality decodability and the predictive benefits of representation augmentation, providing a systematic view of how pretrained protein representations encode and expose information relevant to structural model quality.

## Results

We organized the study around three complementary questions that probe distinct aspects of quality-related information in pretrained protein representations (**Fig. 1**). We first examined whether structural quality is reflected in the latent spaces of structure-dependent models by comparing CASP16 decoy representations with those of their corresponding native structures. We then tested whether residue-level quality can be decoded directly from frozen representations using a common lightweight prediction head (Framework A). Finally, we evaluated the incremental predictive value of these representations when integrated into DeepAccNet (Framework B). Six pretrained models spanning sequence-only, structure-aware, inverse-folding, structure-conditioned and multimodal paradigms were evaluated; model configurations and training procedures are described in Methods and **Supplementary Table S1**.

**Figure 1.**
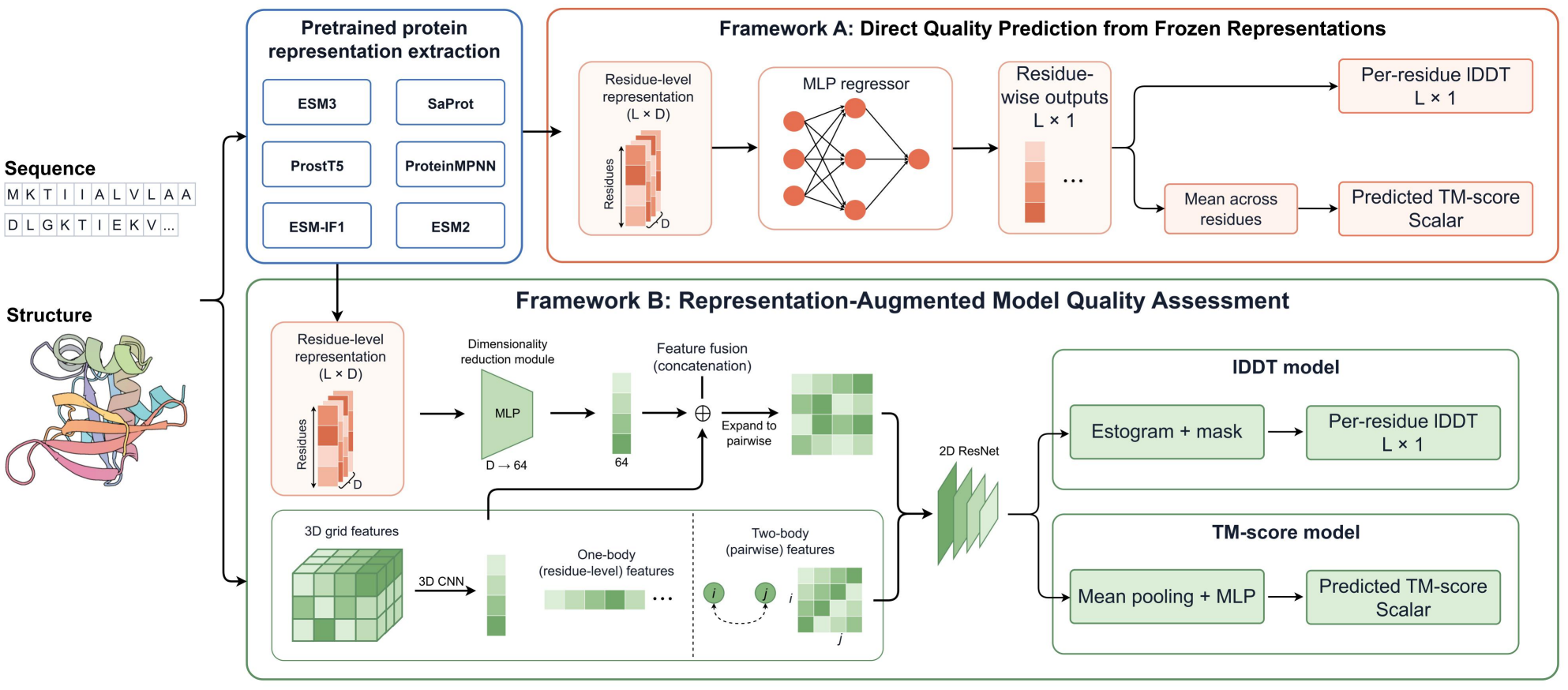
Overview of the frameworks for evaluating pretrained protein representations in model quality assessment. Framework A evaluates direct quality prediction from frozen pretrained representations using a three-hidden-layer MLP. For lDDT prediction, the MLP produces a score for each residue. For TM-score prediction, residue-wise MLP outputs are averaged to obtain a single score per decoy. Framework B projects pretrained representations into a common 64-dimensional space and integrates them as auxiliary residue-level features into DeepAccNet. For lDDT prediction, the network predicts pairwise distance-error distributions and native-contact probabilities, from which residue-level lDDT is calculated. For TM-score prediction, these prediction branches are replaced by global mean pooling over the pairwise features and an MLP regression head.

### Structural quality is reflected in structure-dependent representation spaces

We first asked whether structural deviations from the native state are reflected in pretrained representation space. Using the filtered CASP16 monomeric benchmark, we analyzed 52 targets with experimentally determined reference structures and 17,741 decoys for which all five structure-dependent representations were available. For each decoy, we quantified its representation-space proximity to the corresponding native structure and examined its relationship with ground-truth global lDDT scores^47^ (**Fig. 2**). Native and decoy representations were compared at aligned residue positions, and representation distances were normalized independently within each target and representation type to obtain native-proximity scores. ESM2 was excluded because its sequence-only representation is invariant across structural decoys of the same target and therefore cannot encode decoy-specific structural variation. Detailed results for individual pretrained models are provided in **Supplementary Data S1**.

**Figure 2.**
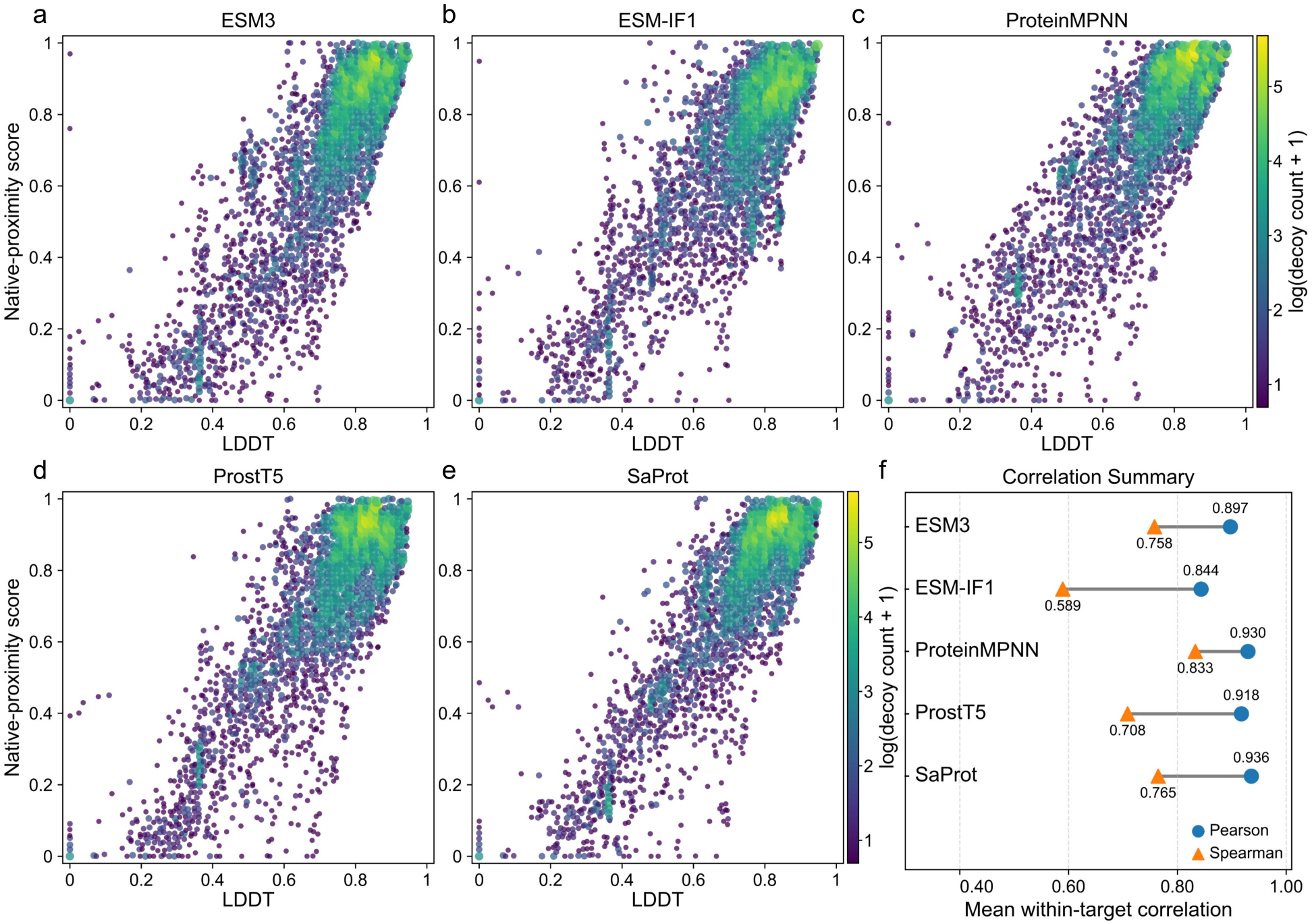
Relationship between native-referenced representation proximity and structural model quality across CASP16 decoys. (a–e) Relationships between native-referenced representation proximity and ground-truth global lDDT for ESM3, ESM-IF1, ProteinMPNN, ProstT5, and SaProt, respectively. The x-axis represents ground-truth global lDDT, and the y-axis represents target-normalized representation proximity to the corresponding native structure. (f) Pearson and Spearman correlations between representation proximity and global lDDT, calculated within each target across its decoys and averaged equally across all targets.

All five representations showed positive associations between native proximity and structural quality. Mean Pearson and Spearman correlations ranged from 0.844 to 0.936 and from 0.589 to 0.833, respectively, indicating that higher-quality decoys generally lie closer to their corresponding native structures in representation space. Among the five representations, SaProt achieved the highest mean Pearson correlation (0.936), with a corresponding mean Spearman correlation of 0.765, whereas ProteinMPNN achieved the highest mean Spearman correlation (0.833) and the second-highest mean Pearson correlation (0.930). ESM3 showed mean Pearson and Spearman correlations of 0.897 and 0.758, respectively, while ProstT5 achieved a relatively high mean Pearson correlation (0.918) but a lower mean Spearman correlation (0.708). ESM-IF1 exhibited the lowest correlations for both metrics (0.844 and 0.589, respectively). The distributions of per-target Pearson and Spearman correlations for each representation are shown in **Supplementary Fig. S1**. Together, these results suggest that structural deviations are systematically reflected in pretrained representation spaces despite substantial differences in model architectures and pretraining paradigms, although the strength and nature of this association vary across representations.

We also performed the corresponding analysis on CASP14, with detailed results provided in **Supplementary Fig. S2** and **Supplementary Data S2**. Using the same target-wise calculation, mean Spearman correlations ranged from 0.681 to 0.769 on CASP14, compared with 0.589 to 0.833 on CASP16. The most pronounced decrease was observed for ESM-IF1 (from 0.747 to 0.589), suggesting that representation-space sensitivity may vary across benchmarks. Because the native–decoy analysis requires access to experimentally determined native structures, it does not constitute a practical MQA procedure. These findings motivate a further question: whether quality-related information can be directly decoded from pretrained representations of candidate structures without access to their native counterparts.

### Quality-related information is decodable from frozen pretrained representations

Direct predictive performance differed markedly across representations and quality measures. For residue-level lDDT prediction on CASP16, SaProt achieved the strongest results, with Pearson and Spearman correlations of 0.533 and 0.495 and an AUC of 0.849, respectively, exceeding the DeepAccNet baseline (0.475, 0.405 and 0.821; **Fig. 3a**). ESM3 ranked second across all three metrics, followed by ESM-IF1 and ProteinMPNN, whereas ProstT5 performed below the baseline. The sequence-only ESM2 baseline achieved Pearson and Spearman correlations of 0.334 and 0.338, respectively, and an AUC of 0.745. All five structure-dependent representations outperformed ESM2 across the three metrics, suggesting that structural information provides additional predictive value beyond sequence-derived properties. For TM-score^48^ prediction, we excluded ESM2 because its sequence-only representations are identical across decoys sharing the same amino acid sequence, preventing it from distinguishing differences in structural quality among these decoys. SaProt achieved the highest Pearson correlation (0.803 versus 0.629 for DeepAccNet; **Fig. 3b**) and the highest AUC (0.974 versus 0.938). ESM3 achieved the highest Spearman correlation (0.413), followed by ProteinMPNN (0.404) and SaProt (0.403), all exceeding the baseline (0.298). For model selection, ESM3 achieved the highest mean ground-truth TM-score of the top-ranked models (0.907 versus 0.890 for DeepAccNet; **Fig. 3b**) and the lowest TM-score-based Top-1 loss (0.051; **Supplementary Table S3**), despite SaProt achieving a higher Pearson correlation for TM-score prediction. For lDDT-based model selection, DeepAccNet retained a slightly lower Top-1 loss (0.033) than SaProt (0.036; **Supplementary Table S2**). Per-target analysis of TM-score prediction further supported these differences (**Supplementary Figs. S3–S5**). Relative to DeepAccNet, SaProt and ESM3 achieved significantly higher Pearson correlations, outperforming the baseline on 48 and 42 of 52 targets, respectively (both q < 0.001; paired Cohen’s d = 1.15 and 0.74), whereas ESM-IF1, ProteinMPNN and ProstT5 did not differ significantly from the baseline. Spearman correlations were significantly higher than the baseline for ESM3, ProteinMPNN, SaProt (all q ≤ 0.001) and ESM-IF1 (q = 0.022). In contrast, no representation differed significantly from DeepAccNet in TM-score-based Top-1 loss (all q > 0.7). Full statistical results, including Wilcoxon signed-rank P values, Benjamini–Hochberg-adjusted q values, paired Cohen’s d, and 95% confidence intervals for the mean paired differences, are reported in **Supplementary Table S4**. Together, these results demonstrate that frozen pretrained representations coupled with lightweight prediction heads enable direct prediction of both local and global structural quality. Several representation-based predictors significantly outperformed DeepAccNet in correlation-based TM-score estimation, although these improvements did not translate into statistically significant gains in best-model selection.

**Figure 3.**
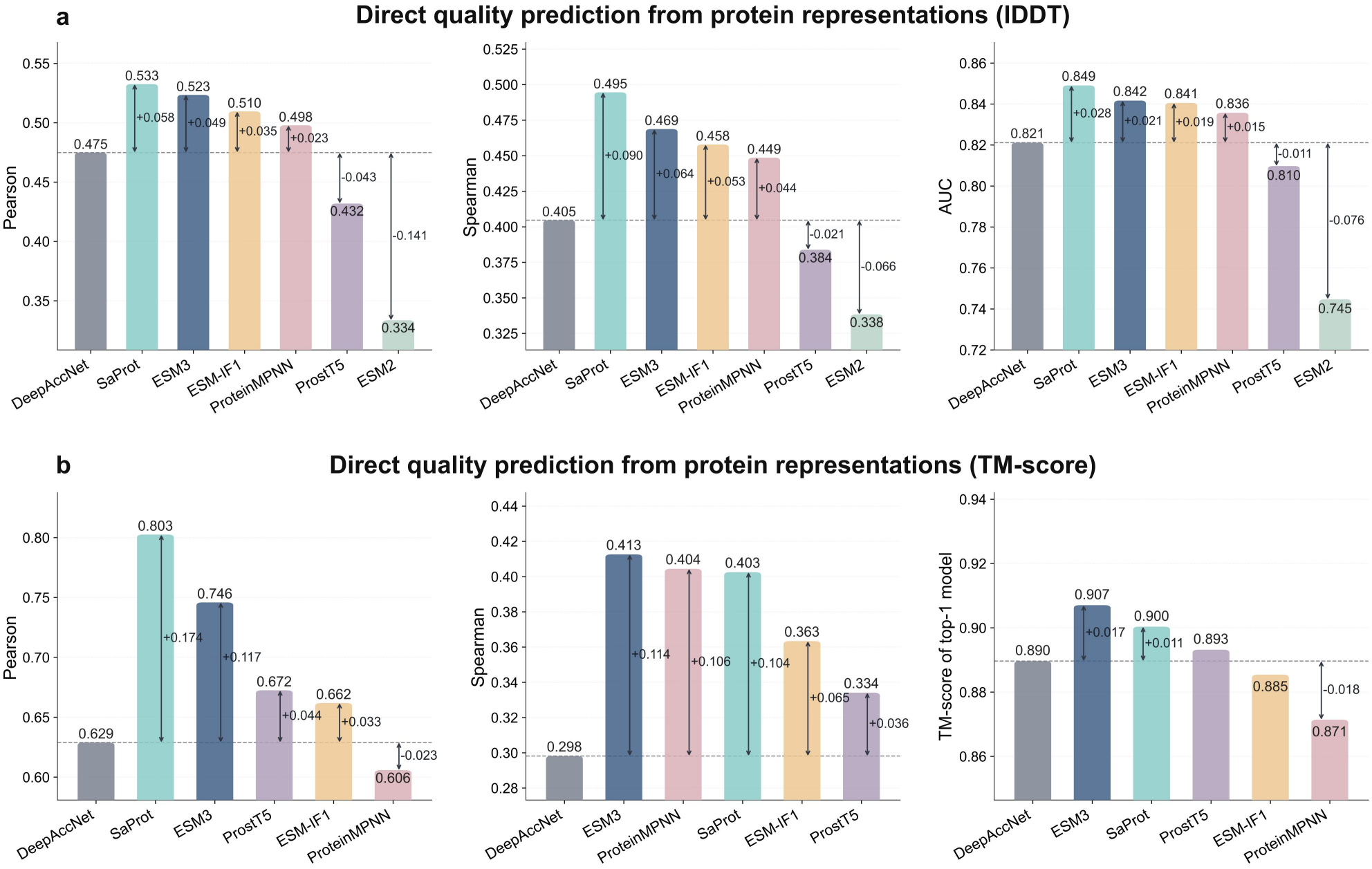
Performance of direct quality prediction from frozen pretrained protein representations on CASP16. (a) Performance of residue-level lDDT prediction, evaluated using Pearson correlation, Spearman correlation, and ROC AUC (with a ground-truth lDDT threshold of 0.5). (b) Performance of decoy-level TM-score prediction, evaluated using Pearson correlation, Spearman correlation, and the mean ground-truth TM-score of the top-ranked models across all 52 targets. For each target, the top-ranked model was selected based on its predicted TM-score. Dashed horizontal lines indicate the DeepAccNet baseline, and arrows with numerical annotations indicate differences relative to the baseline.

We additionally evaluated direct quality prediction on CASP14 (**Supplementary Fig. S6**), providing a comparison with the representation-space sensitivity analysis conducted on the same benchmark. For lDDT prediction, ESM3 achieved the strongest standalone performance on CASP14 despite exhibiting the lowest native–decoy correlations among the five structure-dependent representations, further highlighting the distinction between representation-space sensitivity and direct quality decodability. Notably, this ordering differs from that observed on CASP16, where SaProt achieved the strongest standalone lDDT prediction across all three metrics. Several other representations showed strong native-referenced correlations but weaker direct lDDT prediction, while SaProt achieved the strongest standalone performance across all three metrics for TM-score prediction. These results suggest that native-referenced sensitivity alone does not determine direct predictive performance: a representation can respond sensitively to structural deviations without making the corresponding quality information equally accessible to a decoder operating on a candidate model alone.

To further understand the reversal in the relative performance of ESM3 and SaProt, we examined the structural quality distributions of the two benchmarks. The mean reference global lDDT was 0.514 on CASP14, with only 2% of decoys reaching 0.8 or above, compared with 0.759 on CASP16, where 48% of decoys reached this level (**Supplementary Fig. S7**). We therefore stratified decoys by their reference global lDDT and compared the residue-level prediction performance of ESM3 and SaProt within each quality interval using target-wise averaging (**Supplementary Fig. S8**). On CASP14, ESM3 consistently achieved higher mean Pearson and Spearman correlations across all evaluated quality intervals (0.3–0.8). On CASP16, the two representations performed comparably in the 0.3–0.4 interval, with ESM3 showing slightly higher correlations in the 0.4–0.8 intervals and SaProt showing higher correlations in the 0.8–1.0 intervals. For example, in the 0.8–0.9 interval on CASP16, which included 38 qualifying targets, SaProt achieved a mean Spearman correlation of 0.432, compared with 0.395 for ESM3. These results suggest that the relative predictive utility of pretrained representations varies with structural model quality and that differences in decoy quality distributions may partly explain their benchmark-dependent performance.

We further examined pairwise similarity among pretrained representation spaces using linear centered kernel alignment (CKA) (**Supplementary Fig. S9**). Pairwise CKA values ranged from 0.33 to 0.69, indicating substantial variation in representational similarity across models. However, combining multiple pretrained representations produced only marginal and inconsistent improvements in direct quality prediction (**Supplementary Table S5**). Thus, differences in overall representation geometry do not necessarily translate into complementary information that can be exploited for model quality assessment.

Together, these results demonstrate that pretrained protein representations differ substantially in their direct quality decodability, which cannot be inferred solely from native-referenced sensitivity or representational similarity. SaProt showed the strongest overall standalone predictive performance on CASP16, while combining multiple pretrained representations provided limited additional benefits under the tested configurations.

### The benefits of representation augmentation vary across models and tasks

We then examined whether integrating pretrained representations into DeepAccNet provides additional predictive benefits over its conventional structural features. In Framework B, each residue-level representation was projected to a common dimensionality and introduced as an auxiliary input to the DeepAccNet feature-processing backbone. Separate models with task-specific output heads were trained for residue-level lDDT prediction and decoy-level TM-score prediction and evaluated on CASP16 (**Fig. 4**). This analysis differs from standalone decoding: rather than asking how informative a representation is by itself, it assesses the predictive benefit of adding that representation to an established MQA feature set. Detailed results for individual pretrained models are provided in **Supplementary Tables S2-S3** and **Supplementary Data S3-S4**. Corresponding results on CASP14 are provided in **Supplementary Fig. S10**.

**Figure 4.**
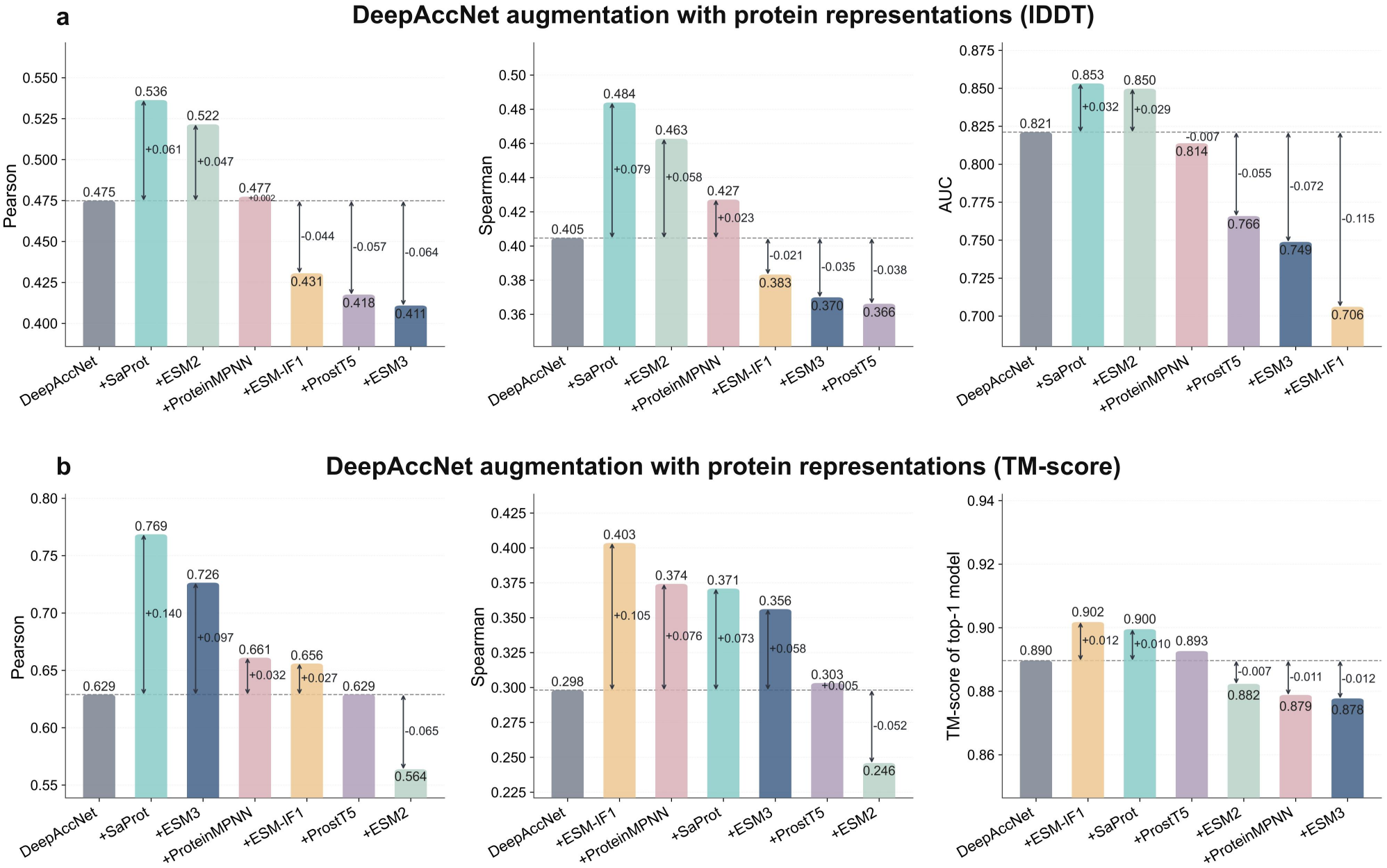
Performance of representation-augmented DeepAccNet on CASP16. (a) Performance of residue-level lDDT prediction, evaluated using Pearson correlation, Spearman correlation, and ROC AUC (with a ground-truth lDDT threshold of 0.5). (b) Performance of decoy-level TM-score prediction, evaluated using Pearson correlation, Spearman correlation, and the mean ground-truth TM-score of the top-ranked models across all 52 targets. For each target, the top-ranked model was selected based on its predicted TM-score. Dashed horizontal lines indicate the unaugmented DeepAccNet baseline, and arrows with numerical annotations indicate differences relative to the baseline.

Augmenting DeepAccNet with pretrained representations improved performance in several representation–task combinations. For lDDT prediction, SaProt + DeepAccNet achieved the highest Pearson correlation and AUC among augmented models (0.536 and 0.853), together with a Spearman correlation of 0.484, corresponding to increases of 12.8%, 3.9% and 19.5% over DeepAccNet alone (0.475, 0.821 and 0.405); ESM2 + DeepAccNet showed similar gains (0.522, 0.850 and 0.463). For TM-score prediction, SaProt + DeepAccNet significantly increased the Pearson correlation from 0.629 to 0.769 (+22.3%; q < 0.001, paired Cohen’s d = 0.97), ESM-IF1 + DeepAccNet significantly increased the Spearman correlation from 0.298 to 0.403 (+35.2%; q = 0.004, d = 0.45), and ESM-IF1 + DeepAccNet also selected top-1 models with the highest mean TM-score (0.902, compared with 0.890 for the baseline; **Fig. 4b**) (**Supplementary Figs. S3–S5** and **Supplementary Table S4**).

Despite these improvements over DeepAccNet, the augmented models did not consistently outperform their corresponding standalone predictors. For lDDT prediction, SaProt performed best in both settings, but augmentation changed its Pearson correlation and AUC only marginally (0.533 to 0.536 and 0.849 to 0.853), whereas ESM3, which ranked second among standalone predictors, fell below the DeepAccNet baseline after augmentation. For TM-score prediction, augmentation increased the Spearman correlation of ESM-IF1 from 0.363 to 0.403, whereas SaProt + DeepAccNet remained below standalone SaProt in Pearson correlation (0.769 versus 0.803) despite retaining the highest value among augmented models (Supplementary Tables S2–S3).

To further examine the benefits of different representation augmentation approaches, we compared our augmented models with DeepAccNet-Bert for lDDT prediction. DeepAccNet-Bert, an extension introduced in the original DeepAccNet study, incorporates sequence-derived pairwise attention maps from the pretrained ProtBert language model^49^ into the original two-dimensional residue-pair features. In contrast, Framework B integrates pretrained residue-level representations into the one-dimensional residue features of DeepAccNet. DeepAccNet-Bert achieved Pearson and Spearman correlations of 0.550 and 0.544, respectively, and an AUC of 0.797 on CASP14, with corresponding values of 0.415, 0.369 and 0.755 on CASP16. Its performance was slightly below that of the original DeepAccNet on CASP14, with a considerably larger gap on CASP16, indicating that the incorporation of ProtBert-derived attention maps did not consistently improve predictive performance across the two benchmarks. Notably, both SaProt + DeepAccNet and ESM2 + DeepAccNet outperformed DeepAccNet-Bert across all three metrics on both benchmarks (Supplementary Fig. S11). The comparison with ESM2 + DeepAccNet is particularly informative because both approaches employ sequence-only pretrained protein language models but differ in their representation types and integration strategies.

These results indicate that strong standalone predictive performance does not necessarily translate into greater benefits when pretrained representations are integrated into an established MQA network. The benefits of representation augmentation vary across representations, prediction tasks and benchmarks, and may further depend on how pretrained information is integrated into the existing feature-processing architecture.

### Comparison with conventional quality assessment methods

To determine whether the quality-related information identified in pretrained representations translates into competitive performance in a practical assessment setting, we compared SaProt + DeepAccNet, the ESM3 standalone predictor and the DeepAccNet baseline with representative methods from the CASP14 local quality-assessment benchmark (**Fig. 5**). We used CASP14 for this retrospective comparison to enable a unified re-evaluation of archived residue-level predictions from participating QA methods. Official CASP14 QA2 residue-level predictions were re-evaluated using a unified pipeline based on C_β_-lDDT reference quality. The overall comparison included all targets available for each method, and the multidomain analysis focused on the 22 multidomain targets in the test set. Detailed results are provided in **Supplementary Tables S6–S8** and **Supplementary Data S5**.

**Figure 5.**
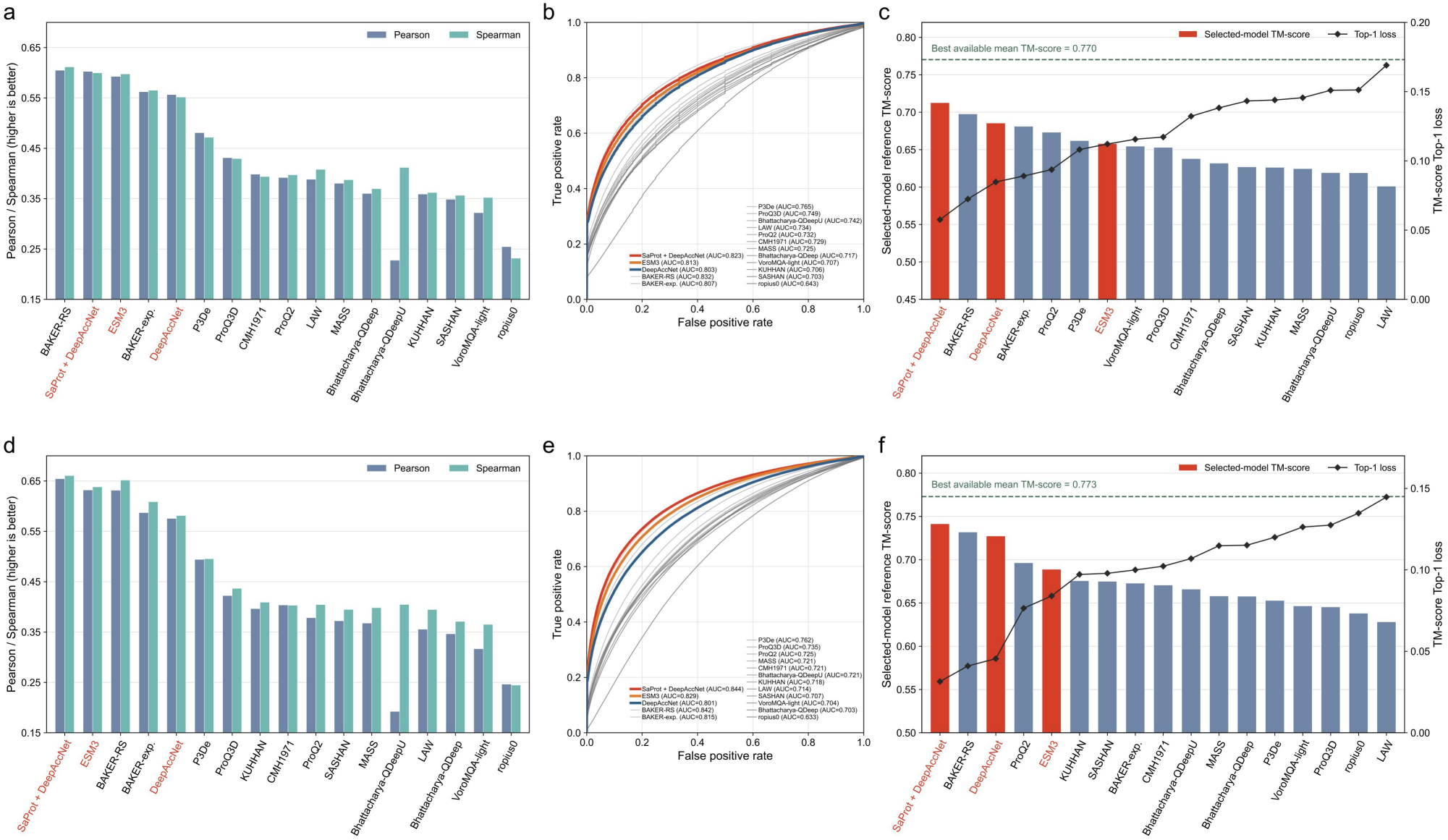
Retrospective comparison with representative CASP14 quality assessment methods. Panels (a, b) show residue-level lDDT prediction performance across the targets available for each method, and panels (d, e) show performance on the 22 multidomain targets. Panels (a, d) show Pearson and Spearman correlations, and panels (b, e) show macro-averaged ROC curves. Panels (c, f) show the mean reference TM-score of the models ranked first by each method and the corresponding TM-score Top-1 loss. Dashed horizontal lines show the mean of the highest available reference TM-score per target.

We evaluated complementary aspects of residue-level quality estimation and model selection. Pearson and Spearman correlations quantified agreement between predicted and reference residue-level Cβ-lDDT values, while ROC-AUC measured discrimination between accurate and inaccurate residues. For each target, we evaluated the model ranked first by each method using its official reference TM-score. TM-score Top-1 loss was calculated as the difference between the highest reference TM-score among the candidates evaluated by that method and the reference TM-score of its selected model.

Across the full CASP14 benchmark, SaProt + DeepAccNet performed consistently among the leading methods (**Fig. 5a–c**). It achieved the highest mean reference TM-score for the selected models (0.713) and the lowest TM-score Top-1 loss (0.058) in Fig. 5c. It ranked second for Pearson correlation (0.603), Spearman correlation (0.600) and ROC-AUC (0.823), closely approaching BAKER-RS (0.605, 0.612 and 0.833, respectively). The ESM3 standalone predictor also remained competitive, ranking among the leading methods for all three residue-level metrics despite relying only on frozen pretrained representations and a lightweight prediction head. By comparison, DeepAccNet alone showed lower Pearson correlation, Spearman correlation and ROC-AUC, indicating that incorporating pretrained representations can improve quality prediction beyond the original DeepAccNet framework.

SaProt + DeepAccNet showed particularly strong performance on multidomain targets (**Fig. 5d– f**). It achieved the strongest performance among the evaluated methods across Pearson correlation, Spearman correlation and ROC-AUC. In Fig. 5f, it also achieved the highest mean reference TM-score for the selected models (0.741) and the lowest TM-score Top-1 loss (0.031). In the multidomain comparison reported in **Supplementary Table S8**, SaProt + DeepAccNet reached Pearson and Spearman correlations of 0.654 and 0.661 and a ROC-AUC of 0.844, compared with 0.632, 0.652 and 0.842 for BAKER-RS and 0.576, 0.581 and 0.801 for DeepAccNet. ESM3 alone also remained competitive, particularly for correlation- and ROC-based measures. The different method orderings across residue-level agreement and model-selection criteria further indicate that these metrics capture complementary aspects of quality assessment.

Together, these CASP14 comparisons extend the representation-level observations to a practical assessment setting: quality-related information encoded in pretrained representations can support competitive quality estimation on its own, while integration with established structural features can improve residue-level assessment and model selection in this benchmark. The CASP16 results, however, show that such integration gains do not generalize uniformly across benchmarks and evaluation objectives.

### Target-level illustration of representation-based model quality assessment

To examine how the benchmark-level differences between conventional structural features and pretrained representations manifest at the target level, we analysed CASP14 target T1079 using DeepAccNet, ESM3 alone and DeepAccNet + ESM3 (**Fig. 6**). Across its 477 decoys, ESM3 showed substantially stronger agreement with ground-truth global lDDT than DeepAccNet, increasing Pearson correlation from 0.813 to 0.884 and Spearman correlation from 0.894 to 0.935, while reducing the mean absolute error from 0.103 to 0.051 (**Fig. 6a,b**). Combining ESM3 with DeepAccNet further increased the Pearson correlation to 0.894 and reduced the mean absolute error to 0.047, although its Spearman correlation (0.924) was slightly lower than that of ESM3 alone (**Fig. 6c**).

**Figure 6.**
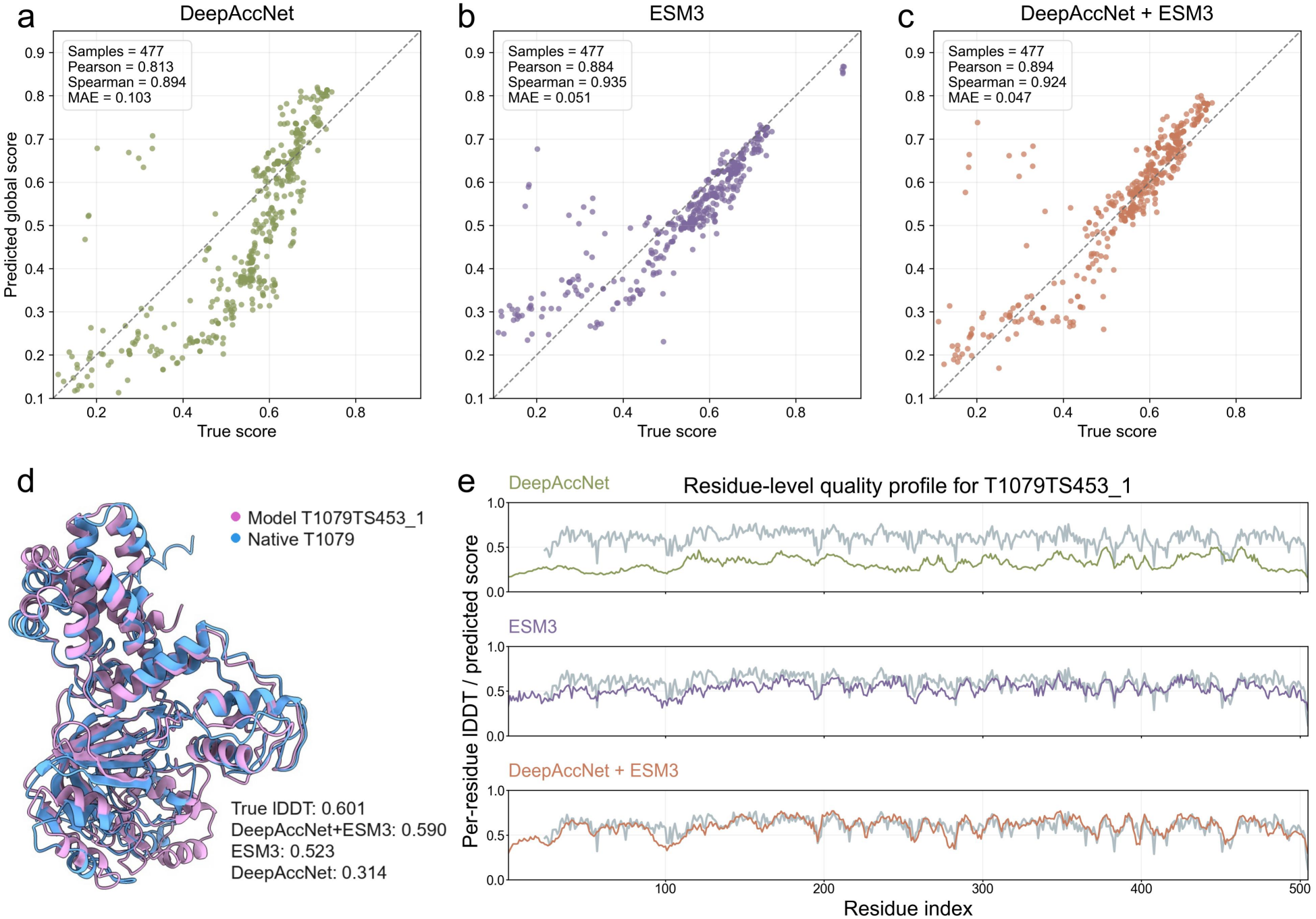
Target-level illustration of representation-based model quality assessment on CASP14 target T1079. (a-c) Global predicted versus ground-truth lDDT for 477 decoys using DeepAccNet, ESM3 alone, and DeepAccNet + ESM3. (d) Superposition of native T1079 and decoy T1079TS453_1. (e) Residue-level ground-truth and predicted quality profiles for T1079TS453_1.

The predictive benefit of the pretrained representation was particularly evident for decoy T1079TS453_1 (**Fig. 6d**). This model retained substantial overall structural similarity to the native structure and had a ground-truth global lDDT of 0.601, yet DeepAccNet markedly underestimated its quality, assigning a score of 0.314. ESM3 substantially reduced this underestimation, predicting a score of 0.523, while integration of ESM3 with DeepAccNet further brought the predicted quality to 0.590, close to the reference value.

The residue-level profiles further illustrate the different behaviour of the two information sources (**Fig. 6e**). ESM3 recovered the broad pattern of local structural quality but produced a comparatively smooth prediction profile. DeepAccNet + ESM3 more closely tracked the reference lDDT profile across the sequence, including finer residue-level fluctuations that were less well captured by ESM3 alone. Thus, this illustrative case demonstrates how pretrained representations can improve quality estimates obtained from conventional structural features, with further refinement possible through feature integration in specific cases.

## Discussion

Our analyses distinguish three related but non-equivalent aspects of pretrained protein representations relevant to structural model quality: sensitivity to structural deviations in representation space, direct decodability of quality-related information, and predictive benefit when integrated with established MQA features. Structure-dependent representations placed higher-quality decoys closer to their native structures in representation space, but this sensitivity did not establish a uniform ordering of standalone predictive performance. ESM3 achieved the strongest direct lDDT prediction on CASP14, whereas SaProt performed best across all three lDDT metrics on CASP16. Quality-stratified analyses further revealed that their relative predictive performance varied with structural model quality, with ESM3 generally performing better on low- to intermediate-quality decoys and SaProt showing higher correlations on high-quality decoys in CASP16. These observations suggest that differences in benchmark quality distributions may partly explain the relative performance of pretrained representations and highlight the importance of considering structural quality composition when evaluating their downstream utility. For TM-score prediction, SaProt achieved the highest Pearson correlation and AUC on both benchmarks, while ESM3 achieved the highest Spearman correlation on CASP16. Notably, gains in correlation-based quality estimation did not necessarily translate into improved best-model selection: on CASP16, SaProt and ESM3 significantly outperformed DeepAccNet in Pearson correlation, whereas no significant differences in Top-1 loss were detected relative to DeepAccNet. Together, these findings indicate that the utility of pretrained representations depends not only on their sensitivity to structural deviations but also on the structural quality distribution, quality measure and evaluation objective.

Integrating pretrained representations with DeepAccNet further demonstrated that strong standalone prediction does not necessarily translate into improved augmented performance. On CASP16, SaProt produced the strongest augmented lDDT results, whereas the highest Pearson correlation, Spearman correlation and AUC for augmented TM-score prediction were achieved by SaProt, ESM-IF1 and ESM3, respectively. Several combinations significantly improved on DeepAccNet alone, whereas others showed no significant gain, and augmentation did not consistently outperform the corresponding standalone predictors. DeepAccNet already represents local atomic environments together with residue-level and pairwise structural information^29^. The value of an additional representation therefore depends not only on the quality-related information it contains, but also on its relationship to the baseline features and how effectively the fusion architecture and training procedure exploit it. These observations highlight the distinction between quality-related information accessible from pretrained representations and the additional predictive value realized through feature integration. Strong standalone predictors may already capture much of the information required for quality estimation, and adding conventional structural features does not necessarily yield further gains under the fusion strategies examined here. More consistent gains may require representation- and task-specific adjustments, although this possibility was not tested in the present study.

These findings argue against treating pretrained protein models as interchangeable feature extractors. Differences among ESM3, SaProt, ProstT5, ESM-IF1 and ProteinMPNN likely arise, at least in part, from their distinct pretraining objectives, input modalities and structural conditioning strategies, which can organize structural information differently within representation space. Importantly, differences in overall representation geometry did not necessarily translate into complementary information for quality prediction. More broadly, our results suggest that downstream utility is shaped by two separable factors: whether task-relevant information is accessible from a representation itself and whether that information adds to what a task-specific model already captures. This distinction may be useful when selecting or combining pretrained protein representations for structure-based prediction tasks beyond MQA.

Several limitations define the scope of these conclusions. The primary benchmark and model training focused on monomeric proteins, and the extent to which the observed representation properties generalize to complex and interface-quality assessment remains to be established. Exploratory evaluations on CASP15 and CASP16 complex targets are provided in **Supplementary Tables S9–S10** and **Supplementary Fig. S12**. On these interface-assessment tasks, the effects of representation augmentation were metric dependent. For CASP15, SaProt + DeepAccNet improved the residue-level lDDT and CAD-score components relative to DeepAccNet (78.0 versus 66.5 and 80.3 versus 53.6, respectively), whereas comparable gains were not observed for the interface-specific Patch QS and Patch DockQ measures. The monomer-trained predictors also remained below methods developed specifically for complex-quality assessment. This limited transfer is consistent with the mismatch between the present training setting and interface-quality assessment: our models were trained using monomeric structures and residue-level quality supervision, while interface-specific metrics additionally depend on inter-chain geometry and contacts that were not explicitly represented in the training objective. Similarly, the pretrained representations evaluated here were extracted and assessed primarily in a single-chain setting and were not optimized specifically for inter-chain quality estimation. These results therefore suggest that extending representation-based MQA to protein complexes will likely require complex-aware training and explicit modelling of inter-chain information.

Several additional considerations should be noted. The evaluated pretrained models differ in their input modalities and pretraining paradigms, and the lightweight decoders used here were intentionally kept simple to enable controlled comparisons rather than to maximize predictive performance. More expressive decoders or task-specific fine-tuning may therefore extract additional quality-related information. Moreover, the native–decoy analysis is correlational, and representation augmentation introduces additional parameters relative to baseline DeepAccNet. Consequently, the observed benefits of representation augmentation cannot be attributed exclusively to complementary information encoded in pretrained representations, as they may also be influenced by model capacity, fusion architecture and training variability. Although the available pretraining-data dates precede CASP16 (**Supplementary Table S11**), temporal separation does not exclude the presence of identical or homologous sequences or related structures in the pretraining corpora, and comprehensive sequence-level overlap analysis was not feasible for all pretrained models. Our results should therefore be interpreted as evidence for representation-space sensitivity, direct quality decodability and context-dependent benefits of feature augmentation, rather than as a causal decomposition of the information encoded by individual pretrained models.

Together, these findings establish structural model quality as a measurable property of pretrained protein representation spaces and highlight the importance of distinguishing information encoded by a representation, quality information directly accessible to a simple predictor, and the additional benefit—if any—obtained through integration with conventional MQA features.

## Methods

### Datasets

We used the monomeric model quality assessment dataset released with DeepAccNet^29^, which contains 7,307 protein targets with approximately 150 decoys per target. We followed the original dataset split, using 6,749 targets for training and 280 targets for validation. The provided per-residue C_β_-lDDT values were used as ground-truth labels for local quality prediction, with C_α_ used for glycine residues.

For independent evaluation, we used monomeric targets and their submitted structural models from the CASP14 and CASP16 benchmarks^6, 8^. To reduce potential overlap with the training set, we excluded CASP targets sharing >30% sequence identity and >80% query coverage with DeepAccNet training targets (**Supplementary Fig. S13**). This filtering excluded one CASP14 target (T1045s1) and four CASP16 targets (T1280, T1292, T1294v1 and T1294v2). For CASP16, we additionally excluded T1228v1, T1228v2 and T1239v2 to remove targets with redundant full-length sequences, yielding 52 targets with distinct sequences.

For CASP14, the residue-level lDDT evaluation included 10,478 decoys from 70 targets. The native–decoy representation-space analysis included 10,178 decoys from 68 targets after excluding two targets without verified experimental native structures (T1085 and T1086). The TM-score evaluation included 9,878 decoys from 66 targets after excluding four targets without matching official reference TM-scores (T1048, T1062, T1072s1 and T1098).

For CASP16, both the native–decoy representation-space analysis and residue-level lDDT evaluation included 17,741 decoys from 52 targets. The TM-score evaluation included 17,539 decoys from the same 52 targets, for which valid predictions from all evaluated predictors and matching official reference TM-scores were available.

### Model-quality labels and evaluation metrics

Structural model quality was assessed at both residue and model levels using the local Distance Difference Test (lDDT) and Template Modeling score (TM-score), respectively. lDDT is a superposition-free measure that quantifies the preservation of local interatomic distances between a structural model and its experimentally determined reference structure^47^. Per-residue Cβ-lDDT values were used as ground-truth labels for local quality prediction, with Cα used for glycine residues. TM-score measures the global structural similarity between a predicted model and its reference structure, with higher values indicating greater structural accuracy^48^. Model-level TM-scores were used as ground-truth labels for global quality prediction.

Predictive performance was evaluated using Pearson correlation, Spearman correlation, and the area under the receiver operating characteristic curve (AUC). Pearson correlation measures linear agreement between predicted and ground-truth quality scores, whereas Spearman correlation measures rank consistency. For residue-level lDDT prediction, correlations were calculated across valid residues within each decoy, averaged across decoys within each target, and then averaged equally across targets. For model-level TM-score prediction, correlations were calculated across decoys within each target and averaged equally across targets. For residue-level AUC calculation, residues with ground-truth Cβ-lDDT ≥ 0.5 were treated as positive samples. For model-level AUC calculation, decoys with ground-truth TM-scores ≥ 0.5 were treated as positive samples.

Model-selection performance was primarily evaluated using the mean ground-truth TM-score of the top-ranked models across targets. For each target, candidate models were ranked either by their mean predicted residue-level lDDT or by their predicted TM-score, depending on the prediction task. We additionally evaluated Top-1 loss, defined as the difference between the highest ground-truth quality score among the evaluated candidate models and the ground-truth quality score of the top-ranked model. Top-1 loss was calculated separately for each target and averaged equally across targets.

### Representation-based MQA frameworks and feature extraction

We used two complementary frameworks to assess pretrained protein representations for model-quality assessment (**Fig. 1**). Framework A measures how directly protein model quality can be decoded from frozen representations using lightweight predictors. Framework B evaluates the incremental predictive value of pretrained representations when incorporated into DeepAccNet as auxiliary residue-level features. Together, these frameworks quantify standalone predictive utility and added value within an established MQA model. To facilitate reproducibility and further applications, we provide ProteinRep-MQA, an open-source implementation of both frameworks supporting residue-level lDDT and decoy-level TM-score prediction.

We evaluated frozen residue-level representations from six pretrained protein models spanning distinct conditioning paradigms: the sequence-only model ESM2^36^; the structure-aware models ProstT5 and SaProt^37, 38^; the inverse-folding and structure-conditioned models ProteinMPNN a dnd ESM-IF1^39, 40^; and the multimodal model ESM3^41^. Model versions, input modalities, representation layers, embedding dimensions and preprocessing procedures are summarized in **Supplementary Table S1**. To assess possible pretraining-data overlap as far as the available documentation permitted, we summarized the reported or inferred dates and sources of pretraining data for the six models (**Supplementary Table S11**). These checks establish temporal context but do not constitute a comprehensive sequence- or structure-level overlap analysis of each pretraining corpus against the CASP targets.

For each model, residue-level representations were extracted from the pretrained network without parameter updating. Special tokens and auxiliary positions not corresponding to protein residues were removed, and representation tensors were aligned to the residue order of the corresponding structural model. Samples were excluded if representation extraction failed, quality labels were unavailable or representation length was inconsistent with residue-level labels. Because ESM2 depends only on amino acid sequence, it produces identical representations for decoys sharing the same sequence. ESM2 was therefore excluded from the native–decoy representation-space analysis and TM-score prediction in Framework A, but was included as a sequence-only baseline for residue-level lDDT prediction in Framework A and retained for both prediction tasks in Framework B.

For Framework B, the original DeepAccNet inputs were retained unchanged. These include local three-dimensional atomic environments, residue-level features and pairwise geometric descriptors such as inter-residue distances and orientations^29^. A summary of the original DeepAccNet features and their dimensions is provided in **Supplementary Table S12.**

### Native-decoy representation-distance analysis

To determine whether structural quality is reflected in pretrained representation space, we compared each decoy representation with that of its corresponding native structure on CASP14 and CASP16. This analysis was restricted to structure-dependent pretrained models because sequence-only representations are identical across decoys of the same target.

For each valid native–decoy pair, the residue-level representation matrices were aligned to the corresponding residues. The root-mean-square difference between the decoy and native representations was then calculated as

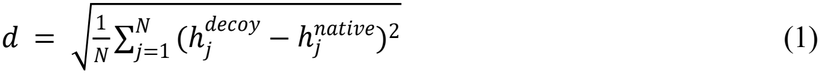

where *N* = *L* × *D*. *L* is the number of aligned residues, and *D* is the representation dimension. Because representation-distance scales differ across targets and representation types, distances were normalized independently within each target. We defined a native-proximity score as

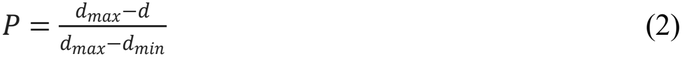

where *d_min_* and *d_max_* denote the minimum and maximum native–decoy distances among all evaluated decoys of the same target. Larger *P* values indicate greater proximity to the native structure in representation space relative to other decoys of the same target. For each representation, Pearson and Spearman correlations between native proximity and ground-truth global lDDT were calculated separately across decoys within each target. The resulting correlation coefficients were then averaged equally across targets within each benchmark.

This native-referenced analysis was used only to characterize representation-space sensitivity to structural quality and was not treated as an operational MQA procedure because it requires access to the experimentally determined native structure.

### Framework A: Direct prediction from frozen representations

To assess direct quality decodability, we trained a lightweight multilayer perceptron (MLP) to predict residue-level lDDT from each frozen pretrained representation. For a decoy of length L, the representation has dimensions *L*×*D*, where *D* is the embedding dimension of the corresponding pretrained model. Each residue representation was processed independently to produce a scalar quality prediction. The MLP contained three hidden layers with 512, 256 and 128 units followed by a linear output layer. ReLU activation and dropout (0.2) were applied between hidden layers. No representation-specific hyperparameter optimization was performed, and the same training protocol was used across models.

Models were trained by minimizing mean squared error (MSE) between predicted and ground-truth residue-level lDDT values using Adam with an initial learning rate of 1×10^−4^ and no weight decay. The learning rate was reduced by a factor of 0.5 after two consecutive epochs without improvement in validation loss. Training was performed for 30 epochs with batches of eight target–decoy samples. During each epoch, one decoy was randomly sampled per target, allowing different conformations to be encountered across epochs while limiting imbalance among targets with different numbers of decoys. Residue representations from sampled decoys were concatenated along the residue dimension for MSE calculation. A random seed of 42 was used, and the checkpoint with the lowest validation MSE was retained. Predicted lDDT values were clipped to [0,1] during validation and inference.

To extend this framework to global structural quality assessment, we trained separate MLP models to predict TM-score from frozen residue representations using the same architecture described above. For each decoy, the scalar outputs of the residue-wise MLP were averaged across residues to obtain a single predicted TM-score. The models were supervised using decoy-level TM-score labels, with MSE calculated between the pooled predictions and the corresponding reference scores. The optimizer, learning-rate schedule, training duration, batch size, target-wise decoy sampling strategy and random seed were unchanged. The checkpoint with the lowest validation TM-score MSE was retained, and pooled predictions were clipped to [0,1] during validation and inference.

### Framework B: Representation-augmented model quality assessment

To evaluate the predictive benefits of representation augmentation within an established MQA framework, we incorporated each residue-level pretrained representation into DeepAccNet^29^. The original architecture combines local atomic environments processed by three-dimensional convolutions with residue-level and pairwise structural features to predict local lDDT and inter-residue distance errors. Pretrained representations were introduced as additional residue-level features, while the remainder of the architecture was kept unchanged for the lDDT task. For TM-score prediction, we modified the original DeepAccNet architecture by replacing its distance-error and contact-mask prediction branches with a global regression head. The final pairwise ResNet features were averaged over both residue dimensions to obtain a 128-dimensional structure-level representation. This representation was passed through an MLP with a 64-unit hidden layer and ELU activation, followed by a scalar output layer with sigmoid activation. Both the unaugmented DeepAccNet baseline and its representation-augmented variants were retrained end to end using ground-truth TM-scores as supervision.

Because the pretrained models produce representations of different dimensionalities, each residue representation was transformed using a common projection module with three fully connected layers mapping the original dimension D to 512, 256 and 64 dimensions. ELU activation was applied after the first two layers. The resulting 64-dimensional representation was concatenated with the original DeepAccNet residue-level features before subsequent network processing.

The same projection and fusion strategy were used for all pretrained representations; only the input dimension of the first projection layer varied across models. For both lDDT and TM-score prediction, the baseline and representation-augmented DeepAccNet models used five residual blocks and 128 base channels and were trained for 200 epochs with Adam using an initial learning rate of 5×10^−4^. The learning rate was exponentially decayed by a factor of 0.99 per epoch, and the batch size was 1. TM-score models were trained by minimizing the mean squared error between predicted and ground-truth TM-scores, and the checkpoint with the lowest validation MSE was retained for inference.

For comparison, we additionally evaluated DeepAccNet-Bert using the pretrained weights released in the original DeepAccNet study. Its performance was assessed on the same CASP14 and CASP16 benchmarks using the same residue-level lDDT evaluation metrics.

### Statistical analysis

Performance differences between methods were assessed at the target level for TM-score prediction on CASP16. For each target (n = 52), Pearson and Spearman correlations between predicted and ground-truth TM-scores were calculated across decoys, and Top-1 loss was calculated as described above, separately for each method. The resulting per-target values were compared between each pretrained-representation-based predictor and DeepAccNet using two-sided Wilcoxon signed-rank tests. Targets were used as the unit of pairing because decoys and residues within the same target are not independent. P values were adjusted for multiple comparisons using the Benjamini–Hochberg false-discovery-rate procedure within each family of comparisons (frozen-representation or representation-augmented predictors for each evaluation metric), and adjusted values (q) < 0.05 were considered statistically significant. Effect sizes were quantified as paired Cohen’s d, defined as the mean per-target difference (method − DeepAccNet) divided by its standard deviation; for Top-1 loss, for which lower values indicate better performance, negative d values therefore indicate an improvement over DeepAccNet. We calculated 95% bias-corrected and accelerated bootstrap confidence intervals for the mean paired differences using 20,000 resamples at the target level. The number of targets on which a method outperformed DeepAccNet is reported where relevant. Statistical analyses were performed in Python using SciPy and statsmodels.

## Data availability

The datasets used in this study are publicly available. Target structures, submitted models and official assessment data for CASP14 and CASP16 were obtained from the archives maintained by the Protein Structure Prediction Center (https://predictioncenter.org/download_area/CASP14/ and https://predictioncenter.org/download_area/CASP16/, respectively). The decoy dataset used for model training was obtained from the DeepAccNet data archive (https://files.ipd.uw.edu/pub/DeepAccNet/decoys8000k.zip). The corresponding training, validation and test splits are available in the official DeepAccNet repository (https://github.com/hiranumn/DeepAccNet/tree/main/data).

## Code availability

The source code for ProteinRep-MQA, including representation extraction, model training, quality prediction and evaluation, is publicly available under the MIT License at https://github.com/junliu621/ProteinRep-MQA.

## Acknowledgements

This work was supported in part by the National Medical Research Council Open Fund – Young Individual Research Grant, Singapore (MOH-OFYIRG25jan-0011 to J.L.), the National Key R&D Program of China (2022ZD0115103 to G.Z.), the National Natural Science Foundation of China (62573386 to G.Z.), the “Pioneer” and “Leading Goose” R&D Program of Zhejiang (2025C01190 to G.Z.), and the Zhejiang Province High-level Talent Special Support Program (2023R5248 to G.Z.), the Ministry of Education, Singapore (MOE-T1251RES2309, MOE-T2EP20125-0014, and MOE-T2EP20225-0028 to Y.Z.), the Agency for Science, Technology and Research (A*STAR), Singapore (IAF-PP H25J6a0034 to Y.Z.), the National Research Foundation, Singapore (NRF-CRP33-2025-0003 and AI4SCT_2025-0014 to Y.Z.).

## Author contributions

J.L., G.Z. and Y.Z. conceived and designed the project. J.L. and Q.Z. implemented the methods, performed the experiments and analyzed the results. L.X., H.W. and B.L. contributed to scientific discussions and interpretation of the results. Q.Z. and J.L. drafted the manuscript. Y.Z. and G.Z. helped edit the manuscript. All authors reviewed and approved the final manuscript.

