## Supplementary Materials for "Pretrained protein representations encode signals of structural model quality"

*[†] These authors contributed equally to this work.*
*[*] Correspondence should be addressed to (junl_sg@nus.edu.sg, zgj@zjut.edu.cn, zhang@nus.edu.sg)*


**Supplementary Table S1. Pretrained protein representations evaluated for model quality assessment.** Summary of the model category, version, parameter size, input modality, representation dimension, and token-handling procedure for each pretrained protein model evaluated in this study.

| Model | Model Category | Model version | Parameters | Input | Output dimension | Token handling |
| --- | --- | --- | --- | --- | --- | --- |
| ESM2 | sequence-only | esm2_t33_650M_UR50D | 650M | sequence | L×1280 | remove BOS/EOS |
| ProstT5 | structure-aware | Rostlab/ProstT5 | 3B | Foldseek 3Di sequence | L×1024 | remove prompt |
| SaProt | structure-aware | SaProt_650M_AF2 | 650M | sequence + 3Di | L×1280 | align to residues |
| ESM-IF1 | structure-conditioned | esm_if1_gvp4_t16_142M_UR50 | 142M | backbone coordinates | L×512 | remove boundary tokens |
| ProteinMPNN | inverse-folding | v_48_020 | 1.66M | backbone coordinates | L×128 | encoder representation |
| ESM3 | multimodal paradigms | esm3_sm_open_v1 (esm3-open) | 1.4B | sequence + structure | L×1536 | align to residues |

**Supplementary Table S2. Performance of pretrained protein representations for residue-level lDDT prediction on CASP16.** Performance of standalone predictors based on frozen pretrained representations, DeepAccNet, and representation-augmented DeepAccNet models. Pearson and Spearman correlations and AUC evaluate residue-level quality prediction, whereas Top-1 loss evaluates decoy selection based on mean predicted residue-level lDDT. Higher values indicate better performance for Pearson, Spearman and AUC, whereas lower values indicate better performance for Top-1 loss.

| Method | Pearson | Spearman | AUC | Top-1 loss |
| --- | --- | --- | --- | --- |
| ESM3 | 0.523 | 0.469 | 0.842 | 0.056 |
| ESM-IF1 | 0.510 | 0.458 | 0.841 | 0.039 |
| ProteinMPNN | 0.498 | 0.449 | 0.836 | 0.058 |
| ProstT5 | 0.432 | 0.384 | 0.810 | 0.072 |
| SaProt | 0.533 | 0.495 | 0.849 | 0.036 |
| ESM2 | 0.334 | 0.338 | 0.745 | N/A |
| DeepAccNet | 0.475 | 0.405 | 0.821 | 0.033 |
| ESM2 + DeepAccNet | 0.522 | 0.463 | 0.850 | 0.053 |
| ESM-IF1 + DeepAccNet | 0.431 | 0.383 | 0.706 | 0.042 |
| ProteinMPNN + DeepAccNet | 0.477 | 0.427 | 0.814 | 0.046 |
| ProstT5 + DeepAccNet | 0.418 | 0.366 | 0.766 | 0.040 |
| SaProt + DeepAccNet | 0.536 | 0.484 | 0.853 | 0.044 |
| ESM3 + DeepAccNet | 0.411 | 0.370 | 0.749 | 0.057 |

**Supplementary Table S3. Performance of pretrained protein representations for TM-score prediction on CASP16.** Performance of standalone predictors based on frozen pretrained representations, DeepAccNet, and representation-augmented DeepAccNet models. Pearson and Spearman correlations and AUC evaluate decoy-level quality prediction, whereas Top-1 loss evaluates decoy selection based on predicted TM-score. Higher values indicate better performance for Pearson, Spearman and AUC, whereas lower values indicate better performance for Top-1 loss.

| Method | Pearson | Spearman | AUC | Top-1 loss | Mean TM-score of top-1 model |
| --- | --- | --- | --- | --- | --- |
| ESM3 | 0.746 | 0.413 | 0.964 | 0.051 | 0.907 |
| ESM-IF1 | 0.662 | 0.363 | 0.880 | 0.072 | 0.885 |
| ProteinMPNN | 0.606 | 0.404 | 0.902 | 0.086 | 0.871 |
| ProstT5 | 0.672 | 0.334 | 0.917 | 0.064 | 0.893 |
| SaProt | 0.803 | 0.403 | 0.974 | 0.057 | 0.900 |
| DeepAccNet | 0.629 | 0.298 | 0.938 | 0.068 | 0.890 |
| ESM2 + DeepAccNet | 0.564 | 0.246 | 0.921 | 0.075 | 0.882 |
| ESM-IF1 + DeepAccNet | 0.656 | 0.403 | 0.888 | 0.056 | 0.902 |
| ProteinMPNN + DeepAccNet | 0.661 | 0.374 | 0.934 | 0.079 | 0.879 |
| ProstT5 + DeepAccNet | 0.629 | 0.303 | 0.952 | 0.065 | 0.893 |
| SaProt + DeepAccNet | 0.769 | 0.371 | 0.968 | 0.058 | 0.900 |
| ESM3 + DeepAccNet | 0.726 | 0.356 | 0.970 | 0.080 | 0.878 |

**Supplementary Table S4. Statistical comparison of TM-score prediction performance with DeepAccNet on CASP16.** Pearson and Spearman correlations and Top-1 loss were computed for each CASP16 target (n = 52), and per-target values of each predictor were compared with those of DeepAccNet using two-sided Wilcoxon signed-rank tests. q values were obtained by Benjamini–Hochberg correction within each family of comparisons (frozen-representation or representation-augmented predictors for each metric). Cohen's d is the paired effect size, defined as the mean per-target difference (method − DeepAccNet) divided by its standard deviation; for Top-1 loss, negative values indicate lower (better) loss than DeepAccNet. Mean paired differences (method − DeepAccNet) are reported with 95% bias-corrected and accelerated bootstrap confidence intervals based on 20,000 resamples of the 52 CASP16 targets. DeepAccNet is the reference method for all comparisons. Bold q values indicate significance at q < 0.05.

| Method | *P* | *q* | Cohen's *d* | Mean paired difference (95% CI) |
| --- | --- | --- | --- | --- |
| **Pearson correlation** | | | | |
| ESM3 | $3.6 \times 10^{-6}$ | $\mathbf{8.9 \times 10^{-6}}$ | 0.74 | 0.1169 [0.0775, 0.1623] |
| ESM-IF1 | 0.041 | 0.064 | 0.16 | 0.0329 [−0.0292, 0.0823] |
| ProteinMPNN | 0.334 | 0.334 | −0.12 | −0.0231 [−0.0754, 0.0304] |
| ProstT5 | 0.051 | 0.064 | 0.23 | 0.0436 [−0.0073, 0.0951] |
| SaProt | $3.2 \times 10^{-9}$ | $\mathbf{1.6 \times 10^{-8}}$ | 1.15 | 0.1736 [0.1351, 0.2169] |
| ESM2 + DeepAccNet | 0.073 | 0.109 | −0.27 | −0.0651 [−0.1613, −0.0165] |
| ESM3 + DeepAccNet | $4.9 \times 10^{-5}$ | $\mathbf{1.5 \times 10^{-4}}$ | 0.49 | 0.0975 [0.0375, 0.1456] |
| ESM-IF1 + DeepAccNet | 0.153 | 0.183 | 0.14 | 0.0270 [−0.0277, 0.0773] |
| ProteinMPNN + DeepAccNet | 0.047 | 0.094 | 0.15 | 0.0321 [−0.0362, 0.0795] |
| ProstT5 + DeepAccNet | 0.891 | 0.891 | 0.00 | 0.0001 [−0.0493, 0.0481] |
| SaProt + DeepAccNet | $3.2 \times 10^{-8}$ | $\mathbf{1.9 \times 10^{-7}}$ | 0.97 | 0.1397 [0.1023, 0.1801] |
| **Spearman correlation** | | | | |
| ESM3 | $3.8 \times 10^{-4}$ | $\mathbf{9.6 \times 10^{-4}}$ | 0.57 | 0.1144 [0.0623, 0.1720] |
| ESM-IF1 | 0.017 | **0.022** | 0.29 | 0.0652 [0.0002, 0.1232] |
| ProteinMPNN | $9.4 \times 10^{-5}$ | $\mathbf{4.7 \times 10^{-4}}$ | 0.64 | 0.1062 [0.0607, 0.1496] |
| ProstT5 | 0.122 | 0.122 | 0.17 | 0.0359 [−0.0217, 0.0895] |
| SaProt | $5.8 \times 10^{-4}$ | $\mathbf{9.6 \times 10^{-4}}$ | 0.53 | 0.1043 [0.0521, 0.1566] |
| ESM2 + DeepAccNet | 0.270 | 0.325 | −0.22 | −0.0523 [−0.1361, −0.0017] |
| ESM3 + DeepAccNet | 0.018 | **0.035** | 0.27 | 0.0579 [−0.0054, 0.1121] |
| ESM-IF1 + DeepAccNet | $6.0 \times 10^{-4}$ | **0.004** | 0.45 | 0.1053 [0.0377, 0.1631] |
| ProteinMPNN + DeepAccNet | 0.003 | **0.010** | 0.33 | 0.0760 [0.0033, 0.1310] |
| ProstT5 + DeepAccNet | 0.548 | 0.548 | 0.04 | 0.0050 [−0.0358, 0.0416] |
| SaProt + DeepAccNet | 0.023 | **0.035** | 0.35 | 0.0727 [0.0171, 0.1281] |
| **Top-1 loss (lower is better)** | | | | |
| ESM3 | 0.284 | 0.722 | −0.15 | −0.0174 [−0.0612, 0.0056] |
| ESM-IF1 | 0.852 | 0.996 | 0.05 | 0.0042 [−0.0155, 0.0283] |
| ProteinMPNN | 0.295 | 0.722 | 0.13 | 0.0182 [−0.0134, 0.0663] |
| ProstT5 | 0.996 | 0.996 | −0.02 | −0.0035 [−0.0442, 0.0450] |
| SaProt | 0.433 | 0.722 | −0.13 | −0.0107 [−0.0388, 0.0084] |

| **Method** | ***P*** | ***q*** | **Cohen's *d*** | **Mean paired difference (95% CI)** |
| --- | --- | --- | --- | --- |
| ESM2 + DeepAccNet | 0.264 | 0.734 | 0.11 | 0.0073 [−0.0092, 0.0266] |
| ESM3 + DeepAccNet | 0.322 | 0.734 | 0.14 | 0.0119 [−0.0087, 0.0367] |
| ESM-IF1 + DeepAccNet | 0.378 | 0.734 | −0.14 | −0.0121 [−0.0378, 0.0081] |
| ProteinMPNN + DeepAccNet | 0.611 | 0.734 | 0.12 | 0.0108 [−0.0104, 0.0403] |
| ProstT5 + DeepAccNet | 0.527 | 0.734 | −0.02 | −0.0030 [−0.0441, 0.0269] |
| SaProt + DeepAccNet | 0.958 | 0.958 | −0.09 | −0.0099 [−0.0554, 0.0093] |

**Supplementary Table S5. Performance of combined pretrained representations on the CASP14 stage-2 benchmark.** Performance of models integrating different combinations of pretrained protein representations. Pearson and Spearman correlations and AUC evaluate residue-level quality prediction, whereas Top-1 loss evaluates model selection performance. Higher Pearson, Spearman, and AUC values and lower Top-1 loss indicate better performance.

| Model | Pearson | Spearman | AUC | Top-1 loss |
| --- | --- | --- | --- | --- |
| esm3 | 0.594 | 0.598 | 0.814 | 0.058 |
| esm3+saprot+prostt5 | 0.604 | 0.610 | 0.820 | 0.050 |
| esmif1+proteinmpnn+saprot | 0.604 | 0.608 | 0.822 | 0.032 |
| esm3+esmif1+saprot | 0.603 | 0.609 | 0.821 | 0.043 |
| esmif1+saprot | 0.604 | 0.608 | 0.821 | 0.032 |
| esm3+proteinmpnn+saprot | 0.603 | 0.609 | 0.821 | 0.042 |
| esm3+esmif1+proteinmpnn+saprot | 0.603 | 0.609 | 0.820 | 0.047 |
| esm3+esmif1 | 0.602 | 0.608 | 0.819 | 0.056 |
| esm3+esmif1+saprot+prostt5 | 0.601 | 0.609 | 0.819 | 0.038 |
| esm3+esmif1+proteinmpnn+prostt5 | 0.601 | 0.605 | 0.820 | 0.043 |
| esm3+saprot | 0.602 | 0.605 | 0.819 | 0.045 |
| esm3+prostt5 | 0.601 | 0.607 | 0.819 | 0.050 |
| proteinmpnn+saprot | 0.600 | 0.605 | 0.821 | 0.037 |
| esm3+proteinmpnn+prostt5 | 0.601 | 0.605 | 0.818 | 0.055 |
| esmif1+saprot+prostt5 | 0.600 | 0.603 | 0.819 | 0.031 |
| esm3+proteinmpnn | 0.599 | 0.604 | 0.818 | 0.049 |
| esm3+esmif1+proteinmpnn | 0.599 | 0.603 | 0.818 | 0.046 |
| esm3+esmif1+prostt5 | 0.596 | 0.603 | 0.818 | 0.046 |
| proteinmpnn+saprot+prostt5 | 0.593 | 0.597 | 0.817 | 0.036 |
| esm3+proteinmpnn+saprot+prostt5 | 0.592 | 0.596 | 0.815 | 0.043 |
| saprot+prostt5 | 0.567 | 0.572 | 0.807 | 0.028 |
| esmif1+proteinmpnn+prostt5 | 0.534 | 0.525 | 0.786 | 0.050 |
| esmif1+prostt5 | 0.531 | 0.520 | 0.784 | 0.050 |
| esmif1+proteinmpnn | 0.524 | 0.517 | 0.783 | 0.046 |
| proteinmpnn+prostt5 | 0.511 | 0.502 | 0.775 | 0.054 |

**Supplementary Table S6. Retrospective comparison with representative CASP14 stage-2 quality assessment methods.** Pearson and Spearman correlations and ROC-AUC are based on residue-level lDDT. For model selection, we report the mean reference TM-score of the models ranked first by each method and the corresponding TM-score Top-1 loss. TM-score model selection covered 66 targets for each method except ProQ2, which covered 64. Rows shaded in grey indicate the methods evaluated in this study.

| Method | Pearson | Spearman | ROC-AUC | Mean reference TM-score | TM-score Top-1 loss |
| --- | --- | --- | --- | --- | --- |
| BAKER-RS | 0.604907 | 0.611531 | 0.832500 | 0.697879 | 0.072437 |
| SaProt + DeepAccNet | 0.602644 | 0.599752 | 0.823485 | 0.712740 | 0.057576 |
| ESM3 | 0.592777 | 0.597608 | 0.812622 | 0.658144 | 0.112172 |
| BAKER-exp. | 0.562288 | 0.565279 | 0.806718 | 0.681237 | 0.089078 |
| DeepAccNet | 0.556601 | 0.551701 | 0.803137 | 0.685543 | 0.084773 |
| P3De | 0.480973 | 0.471789 | 0.765527 | 0.662134 | 0.108182 |
| ProQ3D | 0.431280 | 0.429546 | 0.749217 | 0.653093 | 0.117222 |
| LAW | 0.388427 | 0.408102 | 0.734476 | 0.601250 | 0.169066 |
| ProQ2 | 0.391885 | 0.397365 | 0.732376 | 0.673359 | 0.093685 |
| CMH1971 | 0.398551 | 0.393888 | 0.728792 | 0.638093 | 0.132222 |
| Bhattacharya-QDeepU | 0.227737 | 0.411872 | 0.742359 | 0.619331 | 0.150985 |
| MASS | 0.380382 | 0.387538 | 0.724938 | 0.624697 | 0.145619 |
| Bhattacharya-QDeep | 0.360312 | 0.369790 | 0.716994 | 0.632020 | 0.138295 |
| KUHHAN | 0.359100 | 0.362207 | 0.706312 | 0.626364 | 0.143952 |
| SASHAN | 0.348694 | 0.356544 | 0.702780 | 0.627058 | 0.143258 |
| VoroMQA-light | 0.322001 | 0.352294 | 0.707483 | 0.654684 | 0.115631 |
| ropius0 | 0.254619 | 0.231637 | 0.643347 | 0.619104 | 0.151212 |

**Supplementary Table S7. Multidomain targets included in the CASP14 evaluation.** CASP14 multidomain targets used for the subset analysis, together with the number of domains assigned to each target.

| Target | Number of domains | Target | Number of domains |
|---|---|---|---|
| T1024 | 2 | T1085 | 3 |
| T1030 | 2 | T1086 | 2 |
| T1038 | 2 | T1091 | 4 |
| T1047s1 | 2 | T1092 | 2 |
| T1047s2 | 3 | T1093 | 4 |
| T1050 | 3 | T1094 | 2 |
| T1052 | 3 | T1095 | 4 |
| T1053 | 2 | T1096 | 2 |
| T1058 | 2 | T1098 | 2 |
| T1061 | 3 | T1100 | 2 |
| T1070 | 4 | T1101 | 2 |

**Supplementary Table S8. Retrospective comparison on the CASP14 multidomain target subset.** Pearson and Spearman correlations and ROC-AUC are based on residue-level lDDT across 22 multidomain targets. The mean reference TM-score of the top-ranked models and the TM-score Top-1 loss were computed across the 21 multidomain targets with official reference TM-scores. Rows shaded in grey indicate the representation-based models evaluated in this study.

| Method | Pearson | Spearman | ROC-AUC | Mean reference TM-score | TM-score Top-1 loss |
| --- | --- | --- | --- | --- | --- |
| SaProt + DeepAccNet | 0.654446 | 0.660756 | 0.844347 | 0.741468 | 0.031429 |
| BAKER-RS | 0.631524 | 0.651687 | 0.841762 | 0.731905 | 0.040992 |
| ESM3 | 0.632051 | 0.638339 | 0.829460 | 0.688929 | 0.083968 |
| BAKER-exp. | 0.587079 | 0.608810 | 0.815095 | 0.672937 | 0.099960 |
| DeepAccNet | 0.575528 | 0.581274 | 0.800833 | 0.727421 | 0.045476 |
| P3De | 0.494152 | 0.495553 | 0.762382 | 0.652897 | 0.120000 |
| ProQ3D | 0.422406 | 0.436606 | 0.735347 | 0.645437 | 0.127460 |
| ProQ2 | 0.378383 | 0.404585 | 0.725037 | 0.696429 | 0.076468 |
| CMH1971 | 0.403718 | 0.403110 | 0.721155 | 0.670675 | 0.102222 |
| KUHHAN | 0.396455 | 0.409170 | 0.718339 | 0.675714 | 0.097183 |
| MASS | 0.367673 | 0.398405 | 0.721322 | 0.658095 | 0.114802 |
| Bhattacharya-QDeepU | 0.192341 | 0.404728 | 0.720726 | 0.665992 | 0.106905 |
| SASHAN | 0.372254 | 0.394792 | 0.707035 | 0.675040 | 0.097857 |
| LAW | 0.355614 | 0.394745 | 0.714153 | 0.628214 | 0.144683 |
| Bhattacharya-QDeep | 0.346503 | 0.371119 | 0.702760 | 0.657778 | 0.115119 |
| VoroMQA-light | 0.316782 | 0.365256 | 0.704200 | 0.646627 | 0.126270 |
| ropius0 | 0.246494 | 0.244611 | 0.632966 | 0.638135 | 0.134762 |

**Supplementary Table S9. Retrospective comparison on the CASP15 local interface quality assessment benchmark.** Performance of ESM3, SaProt + DeepAccNet, and representative CASP15 methods evaluated using the official local interface quality assessment metrics, including lDDT, CAD-score, Patch QS-score, and Patch DockQ-score. Total score represents the aggregate performance across these metrics. Higher values indicate better performance. Rows shaded in grey indicate the representation-based models evaluated in this study.

| Group_name | Total_score | lDDT | CAD-score | Patch QS-score | Patch Dockq-score |
| --- | --- | --- | --- | --- | --- |
| GuijunLab-RocketX | 344.55 | 98.46 | 101.32 | 70.90 | 73.86 |
| ModFOLDdockR | 260.17 | 65.80 | 67.87 | 62.41 | 64.09 |
| DeepAccNet | 228.72 | 66.50 | 53.58 | 56.16 | 52.46 |
| ESM3 | 194.73 | 68.49 | 81.14 | 22.98 | 22.11 |
| SaProt+DeepAccNet | 215.41 | 78.02 | 80.30 | 26.81 | 30.28 |
| ModFOLDdockS | 201.18 | 55.95 | 69.37 | 35.74 | 40.12 |
| VoroIF | 184.03 | 37.16 | 31.95 | 57.26 | 57.66 |
| Venclovas | 183.38 | 36.97 | 31.75 | 57.12 | 57.53 |
| ModFOLDdock | 93.83 | 9.30 | 11.05 | 38.30 | 35.19 |
| FoldEver | 72.88 | 21.04 | 12.90 | 22.45 | 16.50 |
| APOLLO | 56.13 | 11.64 | 8.34 | 19.37 | 16.78 |
| Manifold | 38.41 | 2.57 | 4.59 | 16.17 | 15.08 |
| MULTICOM_deep | 32.57 | 3.99 | 5.98 | 13.02 | 9.58 |
| MASS | 21.33 | 4.06 | 3.48 | 6.09 | 7.69 |
| LAW | 20.59 | 6.65 | 4.98 | 4.72 | 4.24 |
| DLA-Ranker | 5.62 | 0.73 | 0.99 | 1.53 | 2.37 |

**Supplementary Table S10. Retrospective comparison on the CASP16 local interface quality assessment benchmark.** Performance of ESM3, DeepAccNet + SaProt, and representative CASP16 methods evaluated using the official local interface quality assessment metrics, including lDDT, CAD-score, Patch QS-score, and Patch DockQ-score. Total score represents the aggregate performance across these metrics. Higher values indicate better performance. Rows shaded in grey indicate the representation-based models evaluated in this study.

| Group_name | Total_score | lDDT | CAD-score | Patch QS-score | Patch Dockq-score |
| --- | --- | --- | --- | --- | --- |
| ModFOLDdock2R | 286.34 | 58.05 | 67.22 | 81.19 | 79.88 |
| ModFOLDdock2 | 286.34 | 58.05 | 67.22 | 81.19 | 79.88 |
| GuijunLab-QA | 277.34 | 77.44 | 68.69 | 64.46 | 66.75 |
| GuijunLab-Human | 248.16 | 72.52 | 62.86 | 55.35 | 57.43 |
| ModFOLDdock2S | 181.88 | 40.57 | 42.49 | 49.58 | 49.24 |
| GuijunLab-PAthreader | 145.94 | 49.78 | 50.77 | 21.99 | 23.40 |
| Guijunlab-Complex | 124.35 | 42.60 | 39.02 | 21.40 | 21.33 |
| GuijunLab-Assembly | 122.93 | 38.64 | 35.87 | 22.24 | 26.19 |
| ESM3 | 69.27 | 27.14 | 25.83 | 8.3 | 7.99 |
| DeepAccNet+SaProt | 52.19 | 16.56 | 18.63 | 8.47 | 8.52 |
| MQA_base | 47.69 | 13.87 | 13.93 | 9.41 | 10.49 |
| MQA_server | 37.95 | 7.26 | 7.50 | 11.79 | 11.41 |
| DeepAccNet | 33.79 | 10.20 | 6.57 | 8.76 | 8.25 |
| MQA | 15.23 | 0.19 | 0.17 | 9.10 | 5.77 |
| ARC | 12.31 | 0.96 | 0.73 | 6.36 | 4.26 |
| VifChartreuseJaune | 11.12 | 0.88 | 0.61 | 5.04 | 4.59 |
| APOLLO | 10.72 | 1.32 | 0.44 | 5.20 | 3.76 |
| VifChartreuse | 10.42 | 0.96 | 2.00 | 4.06 | 3.39 |

**Supplementary Table S11. Training datasets and temporal separation of the evaluated pretrained protein models from CASP16.** Summary of the model checkpoints, training datasets, dataset release or collection dates, and temporal separation from the CASP16 benchmark. Where exact dataset dates were unavailable, inferred upper bounds are provided and explicitly identified.

| Model | Model Used | Model Training Dataset | Dataset Date | Temporal Separation from CASP16? |
|---|---|---|---|---|
| **ESM2** | esm2_t33_650M_UR50D (650M parameters) | UniRef50 clusters. During training, cluster members are sampled dynamically (UR50D). | UniRef release 2021_04, released 17 Nov 2021. | **YES** |
| **ESM3** | esm3-sm-open-v1 (1.4B parameters) | UniRef, MGnify90, JGI, OAS, PDB, AlphaFold DB and ESM Atlas. | UniRef / MGnify90: release 2023_02; JGI / OAS: late Jul 2023; PDB: before 1 May 2020; AFDB v4: Nov 2022; ESM Atlas: v0 and 2023_02(v0 was released in November 2022; v2023_02 is a subsequent update released in March 2023.). | **YES** |
| **ESM-IF1** | esm_if1_gvp4_t16_142M_UR50 (142M parameters) | CATH 4.3 experimental structures plus 12M UniRef50 sequences whose structures were generated by the authors with AlphaFold2. | CATH: PDB snapshot of 1 Jul 2019. Exact UniRef50 release not reported. Inferred upper bound: no later than UniRef 2022_01 / the Apr 2022 public model release. | **YES** |
| **ProteinMPNN** | vanilla_model_weights/v_48_020.pt | Curated multi-chain PDB biological units (biological assemblies). | Training-data snapshot dated 2 Aug 2021: pdb_2021aug02.tar.gz. | **YES** |
| **SaProt** | SaProt_650M_AF2 (650M; AF2-only) | Approximately 40M AlphaFold2 structures retrieved from AFDB using filtered UniProt IDs; no additional 60K-PDB training phase. | Exact AFDB retrieval date not reported. AFDB v3 was released Jul 2022 and v4 in Nov 2022. Inferred upper bound: data collected before checkpoint training in Sep 2023. | **YES** |
| **ProstT5** | Rostlab/ProstT5 | ProtT5-XL-U50 initialization (BFD + UniRef50), followed by training on approximately 17M high-quality AFDB AA / 3Di pairs. | Structure dataset: AFDB UniProt v3, released Jul 2022. Inherited BFD / UniRef50 training predates the ProtT5 release in Mar 2021. | **YES** |

**Supplementary Table S12. Summary of the original input features used by DeepAccNet.** DeepAccNet input features are grouped into one-body residue-level features, two-body residue-pair features, and three-dimensional local atomic environments. The dimensionality and tensor representation of each feature group are shown, where L denotes the number of residues in the protein model.

| Feature level | Feature group | Components | Dimension | Representation |
| --- | --- | --- | --- | --- |
| 1D/one-body | Backbone geometry | Backbone φ and ψ torsion angles represented by sine/cosine values; three backbone bond lengths and three backbone bond angles | 10 | L × 10 |
| 1D/one-body | Amino-acid identity and physicochemical properties | 20-dimensional amino-acid one-hot encoding; 24 BLOSUM62-derived features; normalized distance from protein termini; 7 Meiler physicochemical properties | 52 | L × 52 |
| 1D/one-body | Rosetta intra-residue energy terms | p_aa_pp, rama_prepro, omega, and fa_dun | 4 | L × 4 |
| 1D/one-body | Secondary structure | DSSP-derived secondary-structure one-hot representation | 4 | L × 4 |
| 2D/two-body | Cβ–Cβ distance | Pairwise Cβ distance; Cα is used where Cβ is unavailable | 1 | L × L × 1 |
| 2D/two-body | Rosetta pairwise interaction features | Seven Rosetta pair-energy terms (fa_atr, fa_rep, fa_sol, lk_ball_wtd, fa_elec, hbond_bb_sc, hbond_sc) plus two backbone hydrogen-bond indicators | 9 | L × L × 9 |
| 2D/two-body | Additional inter-residue distance maps | Cβ–Cβ, side-chain tip–tip, Cα–tip, and tip–Cα distances | 4 | L × L × 4 |
| 2D/two-body | Residue-pair orientations | Euler-based residue-pair orientation features together with ω, θ, and φ orientation descriptors, represented using sine/cosine transformations | 18 | L × L × 18 |
| 2D/two-body | Sequence separation | Normalized sequence separation between residue pairs | 1 | L × L × 1 |
| 3D | Local atomic environment | Non-hydrogen atoms within a local residue-centered coordinate frame, grouped into 20 atom types and voxelized on a 24 × 24 × 24 grid | 20 atom-type channels | L × 20 × 24 × 24 × 24 |

**Supplementary Table S13. Retrospective comparison using official CASP14 stage-2 quality assessment metrics.** Performance of the representation-based models evaluated in this study and representative CASP14 participating methods using the official accuracy self-estimate (ASE), AUC, and unreliable local region F1 (ULR-F1) metrics. Higher values indicate better performance for all three metrics. Rows shaded in grey indicate the representation-based models evaluated in this study.

| Method_name | ASE | AUC | ULR-F1 |
| --- | --- | --- | --- |
| BAKER-ROSETTASERVER | 0.761 | 0.822 | 0.271 |
| SaProt+DeepAccNet | 0.747 | 0.817 | 0.271 |
| P3De | 0.779 | 0.803 | 0.247 |
| LAW | 0.780 | 0.767 | 0.238 |
| ProQ3D | 0.775 | 0.786 | 0.233 |
| MASS | 0.772 | 0.758 | 0.240 |
| CMH1971 | 0.754 | 0.775 | 0.242 |
| BAKER-experimental | 0.759 | 0.807 | 0.219 |
| VoroMQA-light | 0.772 | 0.751 | 0.230 |
| Bhattacharya-QDeepU | 0.744 | 0.773 | 0.234 |
| ProQ2 | 0.775 | 0.765 | 0.207 |
| KUHHAN | 0.738 | 0.745 | 0.235 |
| ropius0 | 0.735 | 0.609 | 0.306 |
| SASHAN | 0.749 | 0.742 | 0.225 |
| ESM3 | 0.710 | 0.793 | 0.235 |
| Bhattacharya-QDeep | 0.749 | 0.733 | 0.201 |
| GraphQA | 0.708 | 0.772 | 0.217 |
| VoroCNN-GEMME | 0.774 | 0.716 | 0.173 |
| graph-sh | 0.761 | 0.726 | 0.182 |
| Ornate | 0.767 | 0.695 | 0.182 |
| VoroCNN | 0.770 | 0.701 | 0.167 |
| VoroCNN-GDT | 0.770 | 0.705 | 0.166 |
| DeepAccNet | 0.702 | 0.799 | 0.198 |
| VoroMQA-dark | 0.774 | 0.689 | 0.148 |
| RaptorX-QA | 0.597 | 0.762 | 0.222 |
| VoroMQA-stout | 0.765 | 0.677 | 0.140 |
| LamoureuxLab | 0.702 | 0.749 | 0.180 |
| Jones-UCL | 0.723 | 0.697 | 0.163 |
| ProQ4 | 0.667 | 0.706 | 0.196 |
| 3DCNN_prof | 0.700 | 0.283 | 0.073 |
| QMEANDisCo | 0.699 | 0.280 | 0.076 |

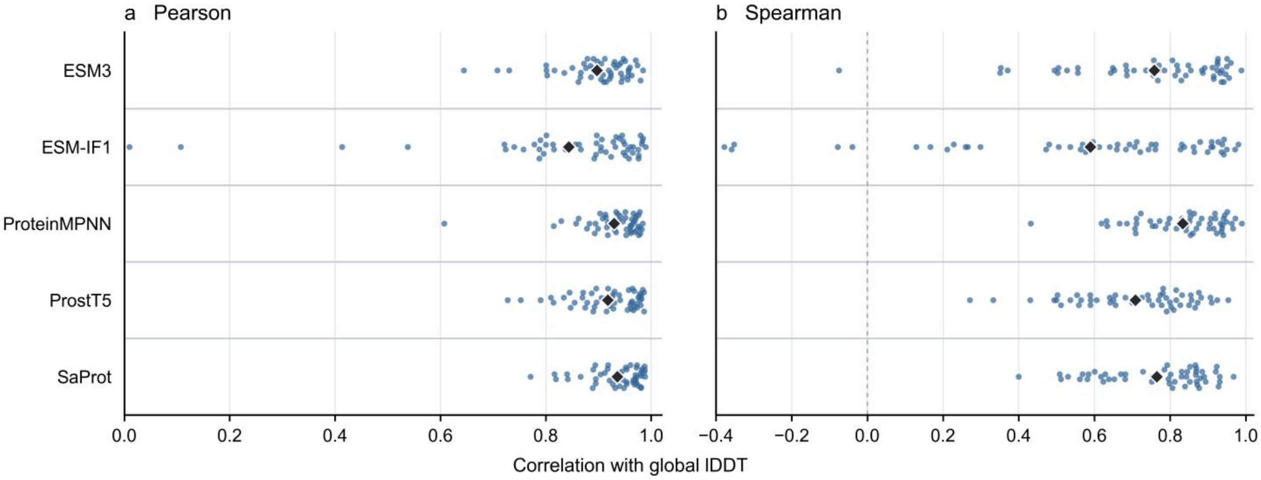


**Supplementary Figure S1. Distributions of per-target correlations between native-referenced representation proximity and global lDDT on CASP16.** (a) Pearson and (b) Spearman correlations calculated across decoys within each target for each of the five structure-dependent representations. Blue dots represent individual targets, and black diamonds indicate the mean correlations across all targets.

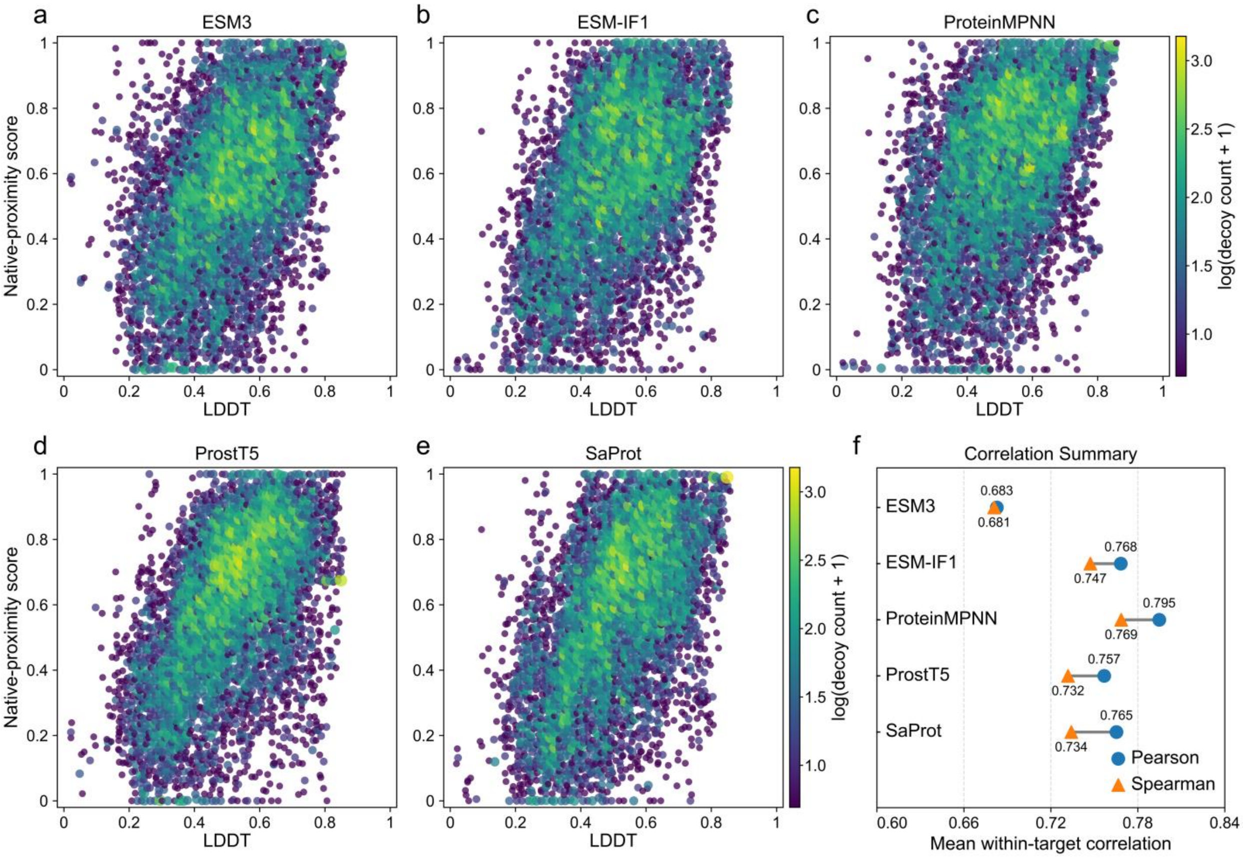


**Supplementary Figure S2. Relationship between native-referenced representation proximity and structural quality across CASP14 decoys.** The x-axis shows ground-truth global lDDT, and the y-axis shows target-normalized representation proximity to the corresponding native structure. Decoys were grouped into two-dimensional bins, with bubble size reflecting decoy count and color indicating log(decoy count + 1). Panels show (a) ESM3, (b) ESM-IF1, (c) ProteinMPNN, (d) ProstT5, and (e) SaProt. (f) Summary of Pearson and Spearman correlations between native proximity and ground-truth lDDT, calculated across decoys within each target and averaged across targets.

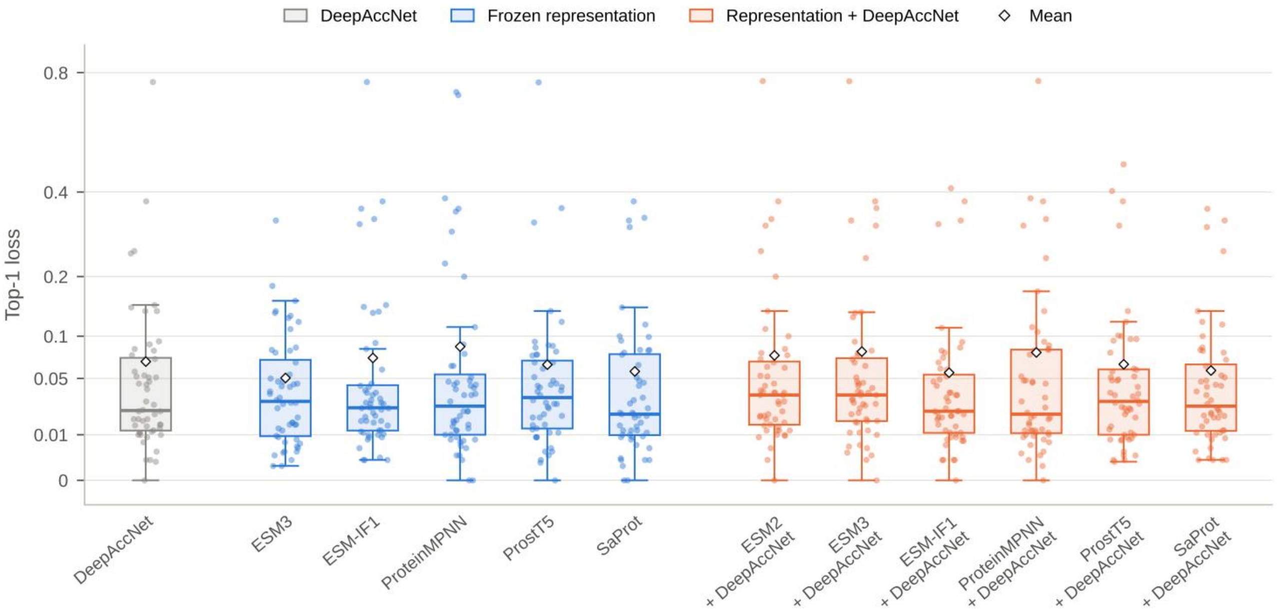


**Supplementary Figure S3. Per-target Top-1 loss for TM-score-based model selection on CASP16.** For each CASP16 target (n = 52), Top-1 loss was calculated as the difference between the highest ground-truth TM-score among all decoys and that of the decoy ranked first by each predictor; lower values indicate better model selection. Results are shown for DeepAccNet (grey), standalone predictors based on frozen pretrained representations (blue), and representation-augmented DeepAccNet models (orange). Each dot represents one target. Boxes show the median and interquartile range; whiskers extend to 1.5× the interquartile range; diamonds indicate the mean. The y-axis is shown on a square-root scale. No method differed significantly from DeepAccNet (two-sided Wilcoxon signed-rank test with Benjamini–Hochberg correction; all $q > 0.05$). Full statistical results are provided in **Supplementary Table S4**.

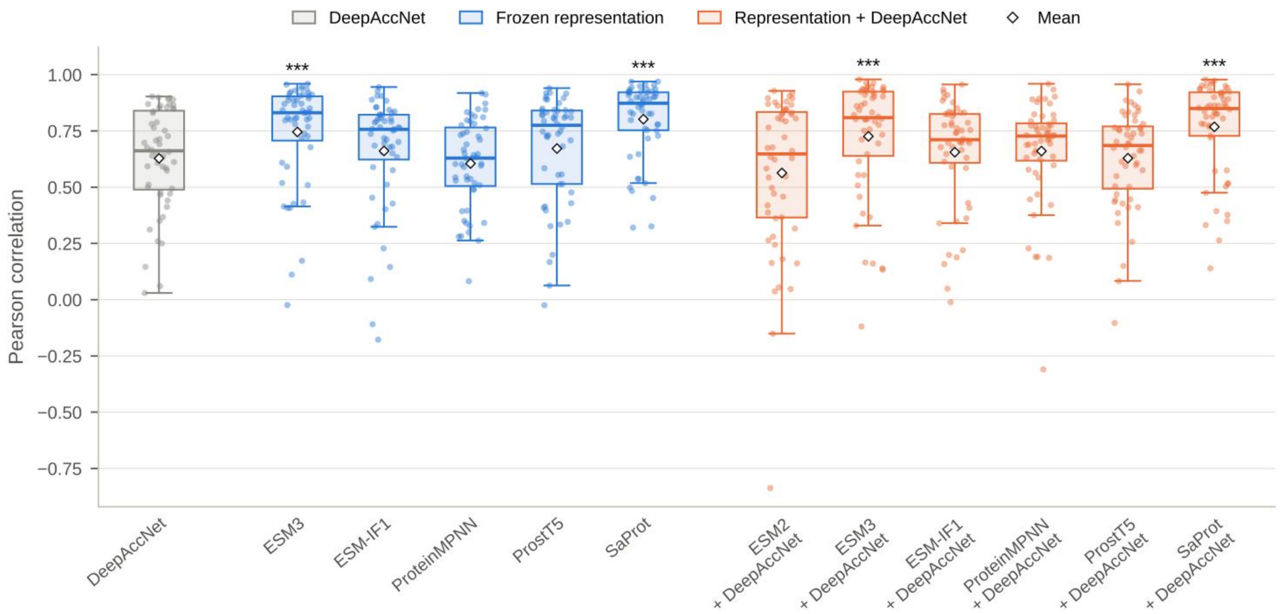


**Supplementary Figure S4. Per-target Pearson correlations for TM-score prediction on CASP16.** For each CASP16 target ($n = 52$), the Pearson correlation between predicted and ground-truth TM-scores was calculated across decoys. Results are shown for DeepAccNet (grey), standalone predictors based on frozen pretrained representations (blue), and representation-augmented DeepAccNet models (orange). Each dot represents one target. Boxes show the median and interquartile range; whiskers extend to 1.5× the interquartile range; diamonds indicate the mean. Asterisks denote significant differences from DeepAccNet (two-sided Wilcoxon signed-rank test with Benjamini–Hochberg correction; *$q < 0.05$, **$q < 0.01$, ***$q < 0.001$). Full statistical results are provided in **Supplementary Table S4**.

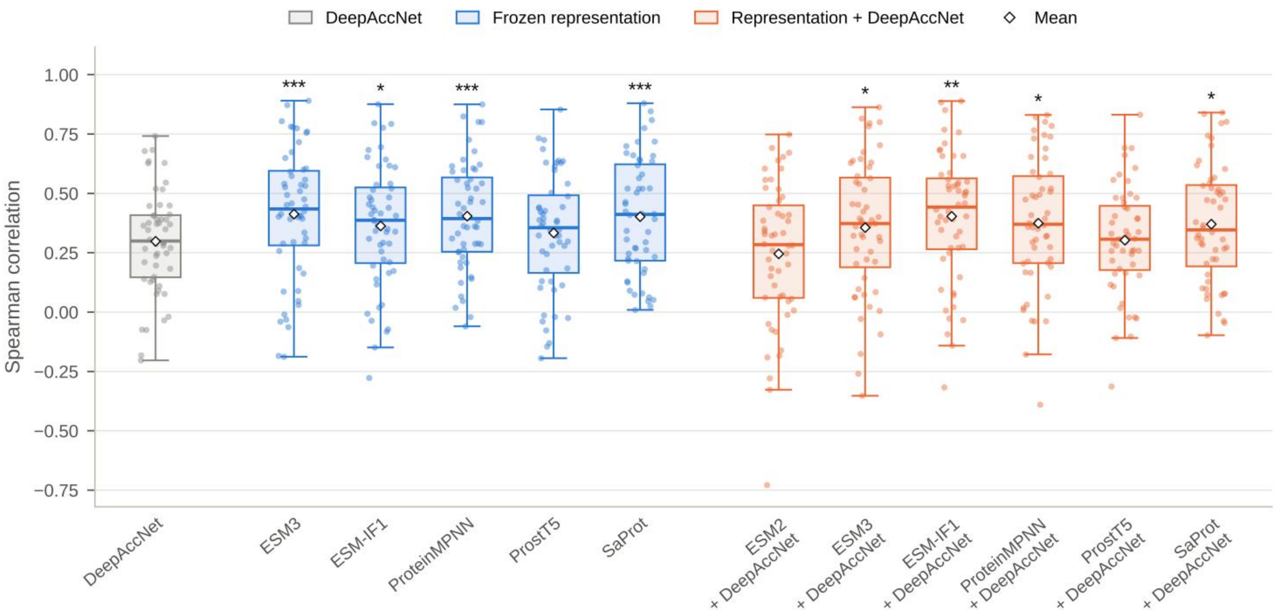


**Supplementary Figure S5. Per-target Spearman correlations for TM-score prediction on CASP16.** For each CASP16 target (n = 52), the Spearman correlation between predicted and ground-truth TM-scores was calculated across decoys. Results are shown for DeepAccNet (grey), standalone predictors based on frozen pretrained representations (blue), and representation-augmented DeepAccNet models (orange). Each dot represents one target. Boxes show the median and interquartile range; whiskers extend to 1.5× the interquartile range; diamonds indicate the mean. Asterisks denote significant differences from DeepAccNet (two-sided Wilcoxon signed-rank test with Benjamini–Hochberg correction; *$q < 0.05$, **$q < 0.01$, ***$q < 0.001$). Full statistical results are provided in **Supplementary Table S4**.

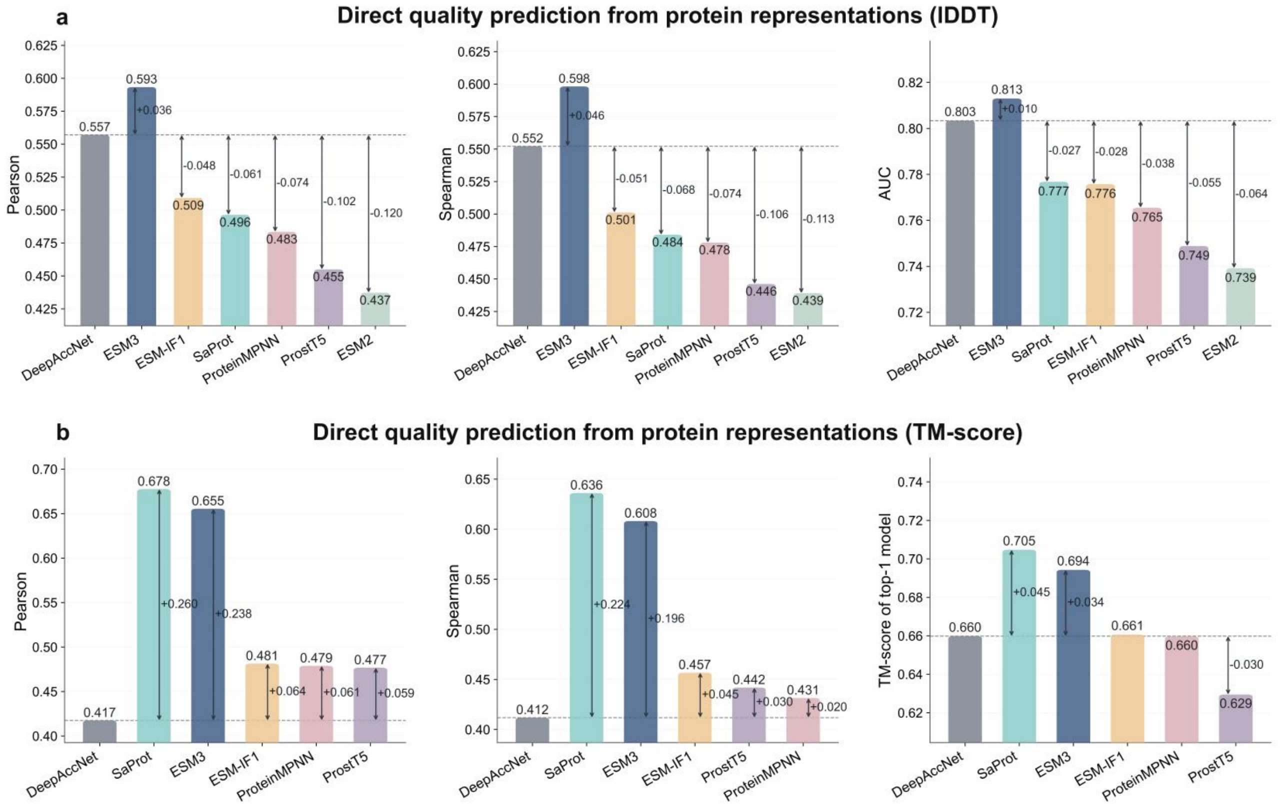


**Supplementary Figure S6. Performance of direct quality prediction from frozen pretrained protein representations on CASP14.** A common lightweight MLP architecture is used for (a) residue-level lDDT prediction and (b) decoy-level TM-score prediction. Panel (a) shows Pearson correlation, Spearman correlation, and AUC. Panel (b) shows Pearson correlation, Spearman correlation, and the mean reference TM-score of the model selected for each target by predicted TM-score. Dashed horizontal lines indicate the standalone DeepAccNet baseline, and numerical annotations show differences relative to this baseline. Detailed results are provided in **Supplementary Data S6–S7**.

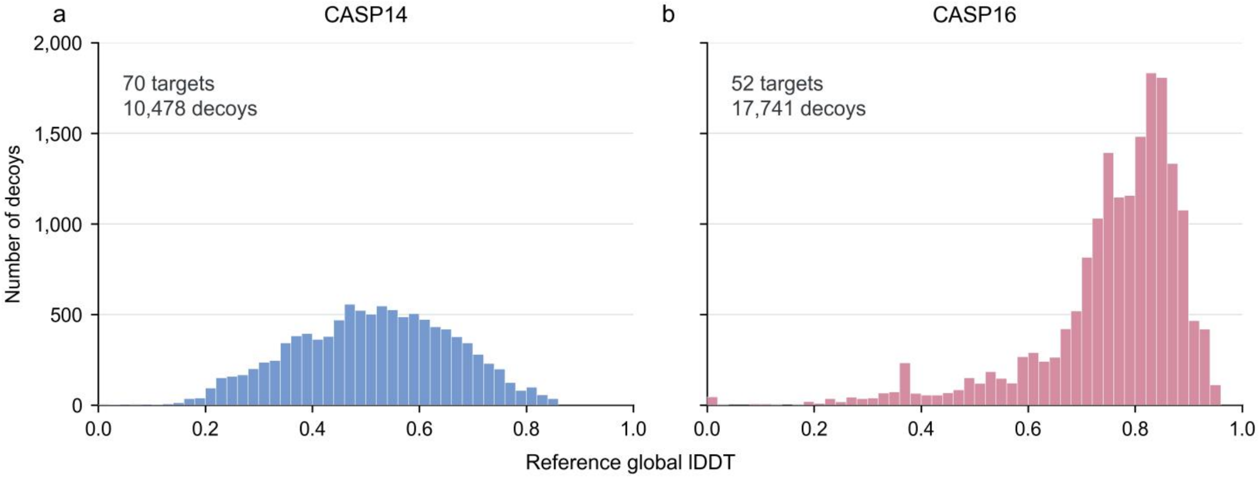


**Supplementary Figure S7. Distribution of reference global lDDT across decoys in the CASP14 and CASP16 benchmarks.** Histograms show the number of decoys per reference global lDDT bin for (a) CASP14 (70 targets, 10,478 decoys) and (b) CASP16 (52 targets, 17,741 decoys). Reference global lDDT averaged 0.514 on CASP14, where 2% of decoys reached 0.8 or above, and 0.759 on CASP16, where 48% of decoys reached this level.

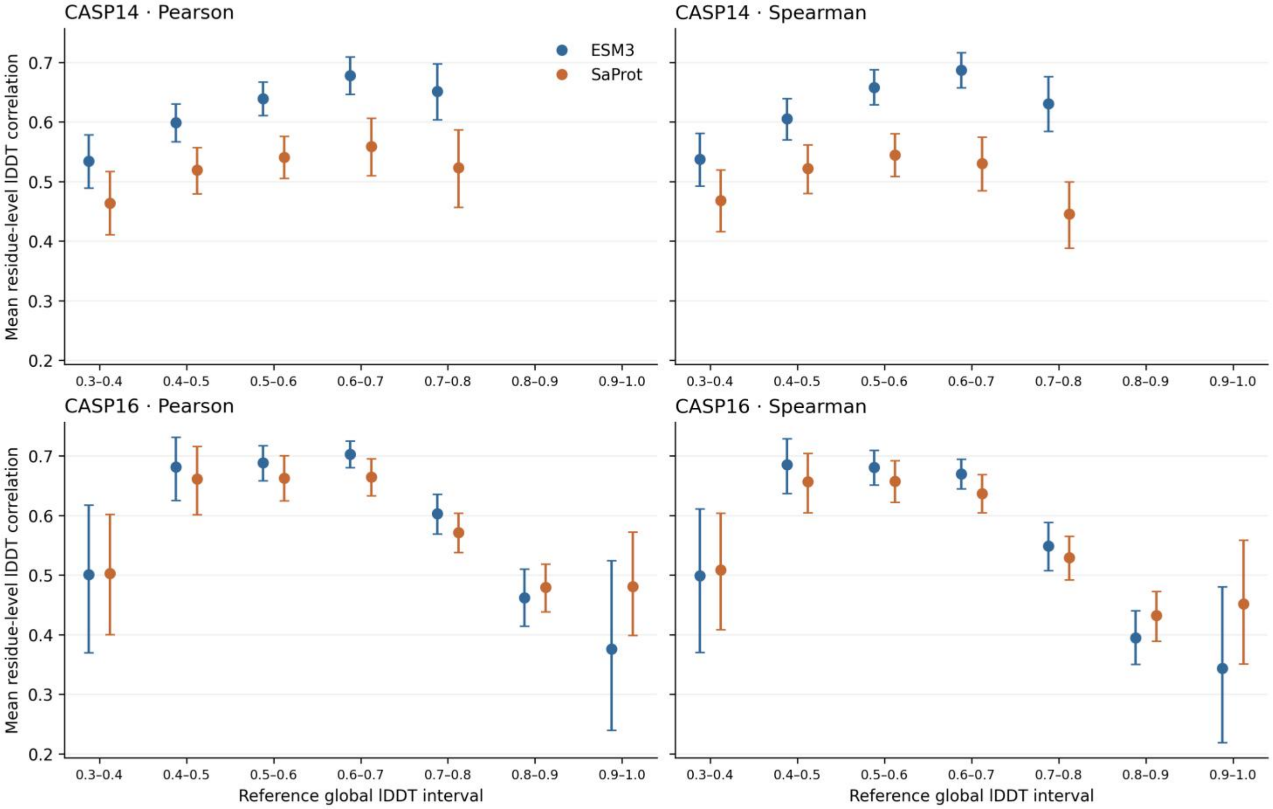



**Supplementary Figure S8. Residue-level lDDT prediction by ESM3 and SaProt stratified by decoy structural quality.** Decoys were grouped by their reference global lDDT. Panels show (top) CASP14 and (bottom) CASP16, with Pearson correlation on the left and Spearman correlation on the right; blue denotes ESM3 and orange denotes SaProt. For each decoy, the correlation between predicted and reference residue-level lDDT was calculated across residues. Values were averaged over decoys belonging to the same target within a quality interval, and targets were then weighted equally within that interval. Points show the across-target mean and error bars show 95% bootstrap confidence intervals obtained by resampling targets 20,000 times. A target contributed to an interval only if at least five of its decoys were evaluable for both representations, and an interval is shown only if at least five targets qualified; on CASP14 the 0.8–0.9 interval had four qualifying targets and the 0.9–1.0 interval had none, so both are omitted. A target may contribute to more than one interval. Error bars describe the mean of each representation separately and are not a test of the difference between representations, which should be assessed from paired per-target comparisons.

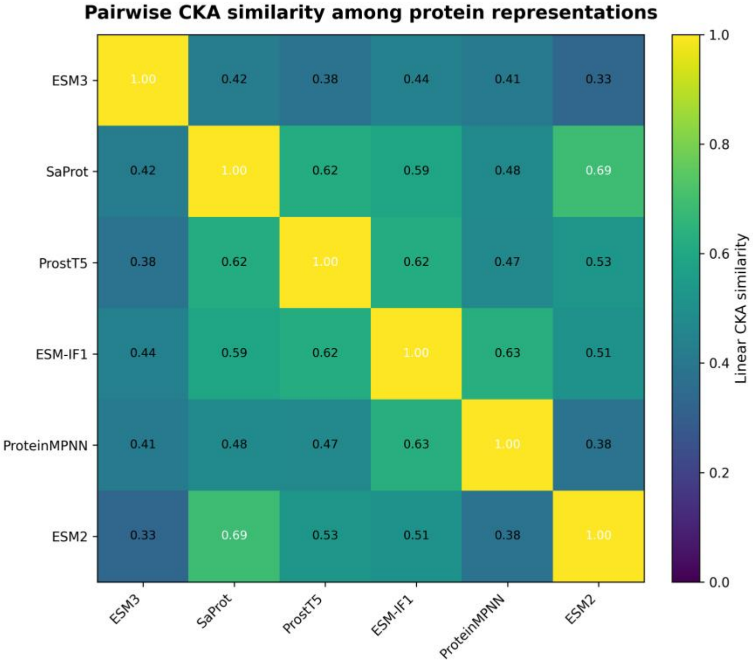


**Supplementary Figure S9. Pairwise similarity among pretrained protein representations on CASP14 measured using linear centered kernel alignment (CKA).** Residue-level representation matrices extracted from ESM3, SaProt, ProstT5, ESM-IF1, ProteinMPNN, and ESM2 for CASP14 protein models were compared pairwise using the standard linear CKA method. Each cell reports the CKA similarity between two representation spaces. Diagonal values correspond to self-comparisons and are equal to 1. Higher off-diagonal values indicate greater similarity between representations, whereas lower values indicate greater representational divergence. This analysis was used to characterize the degree of similarity and divergence among pretrained protein representation spaces.

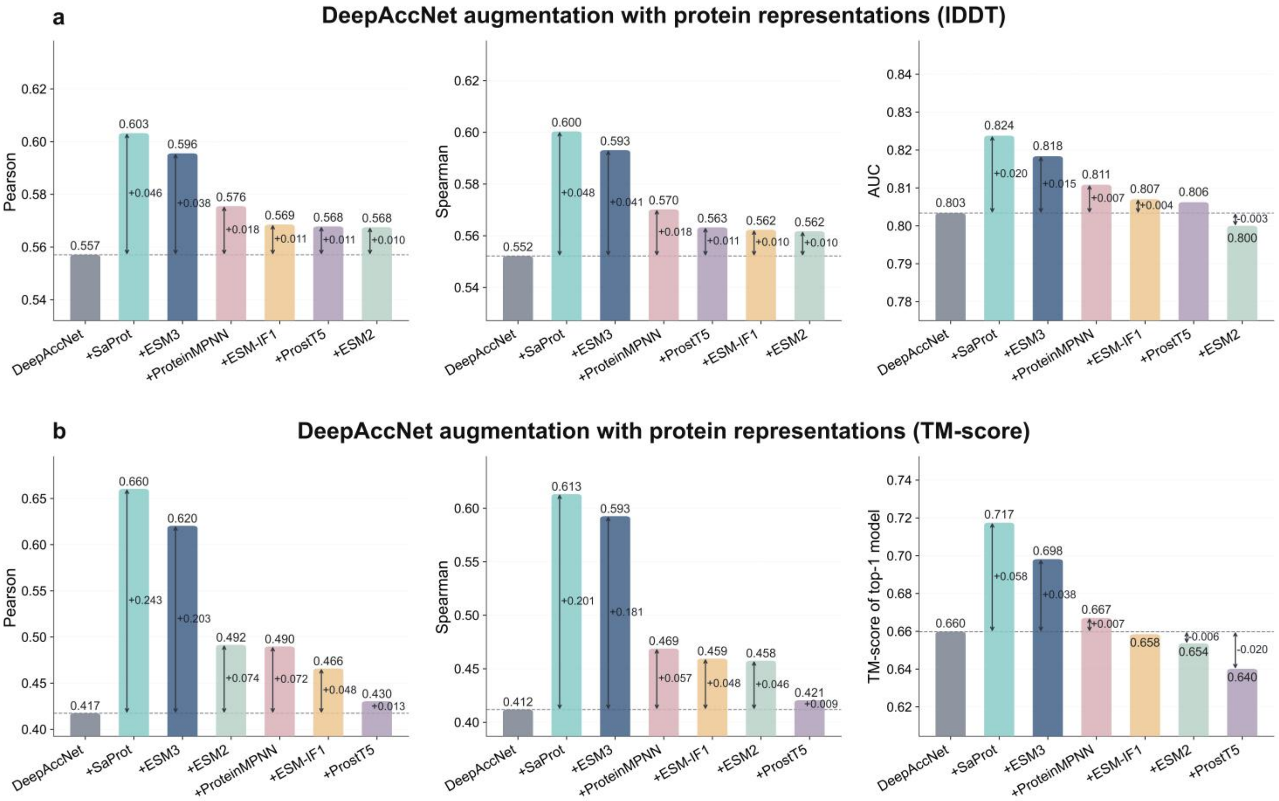


**Supplementary Figure S10. Performance of representation-augmented DeepAccNet on CASP14.** Pretrained protein representations are integrated as auxiliary residue-level features into DeepAccNet for (a) residue-level lDDT prediction and (b) decoy-level TM-score prediction. Panel (a) shows Pearson correlation, Spearman correlation, and AUC. Panel (b) shows Pearson correlation, Spearman correlation, and the mean reference TM-score of the model selected for each target by predicted TM-score. Dashed horizontal lines indicate the standalone DeepAccNet baseline, and numerical annotations show differences relative to this baseline. Detailed results are provided in **Supplementary Data S6–S7**.

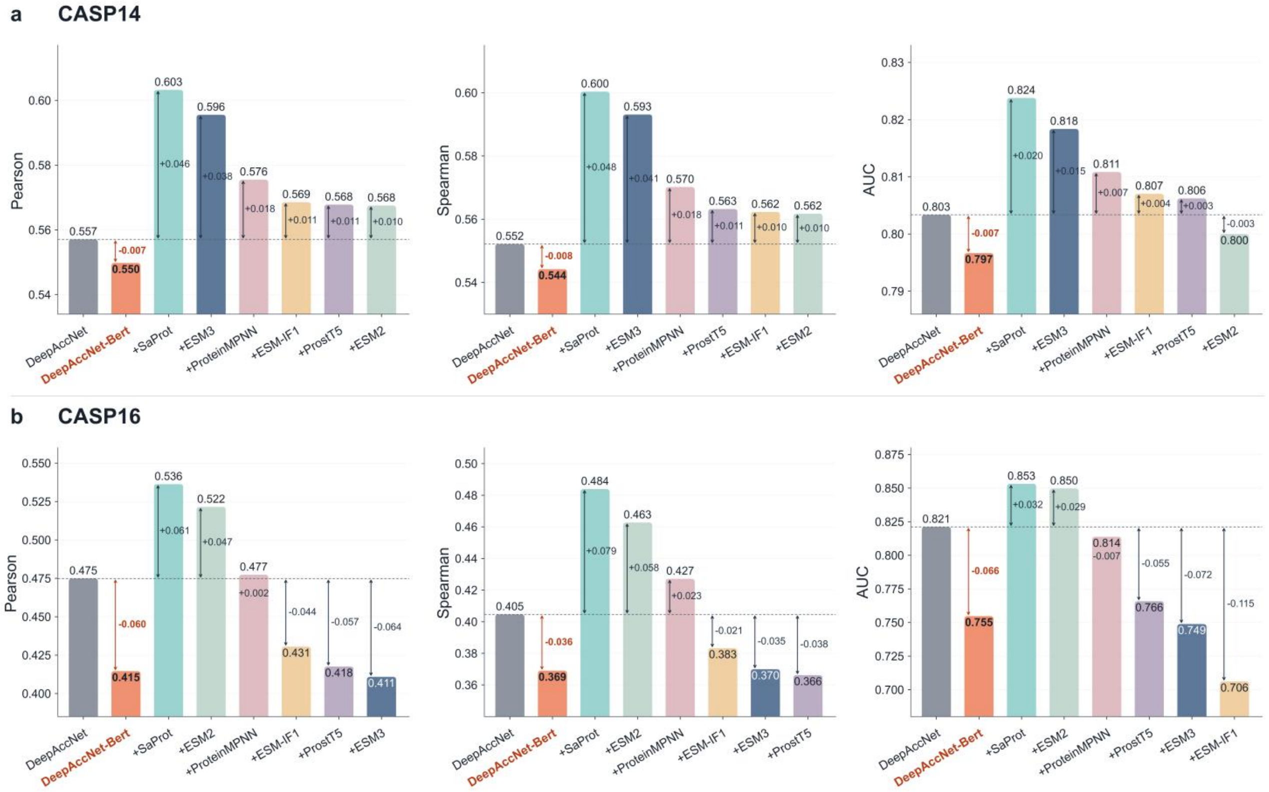


**Supplementary Figure S11. Comparison of representation-augmented DeepAccNet models with DeepAccNet-Bert for residue-level lDDT prediction.** Performance of DeepAccNet, DeepAccNet-Bert (+Bert), and the six representation-augmented DeepAccNet models in Framework B on (a) CASP14 and (b) CASP16. From left to right, panels show Pearson correlation, Spearman correlation, and ROC AUC, with a ground-truth lDDT threshold of 0.5 for AUC calculation. Orange bars highlight DeepAccNet-Bert. Dashed horizontal lines indicate the unaugmented DeepAccNet baseline, and numerical annotations indicate differences relative to this baseline.

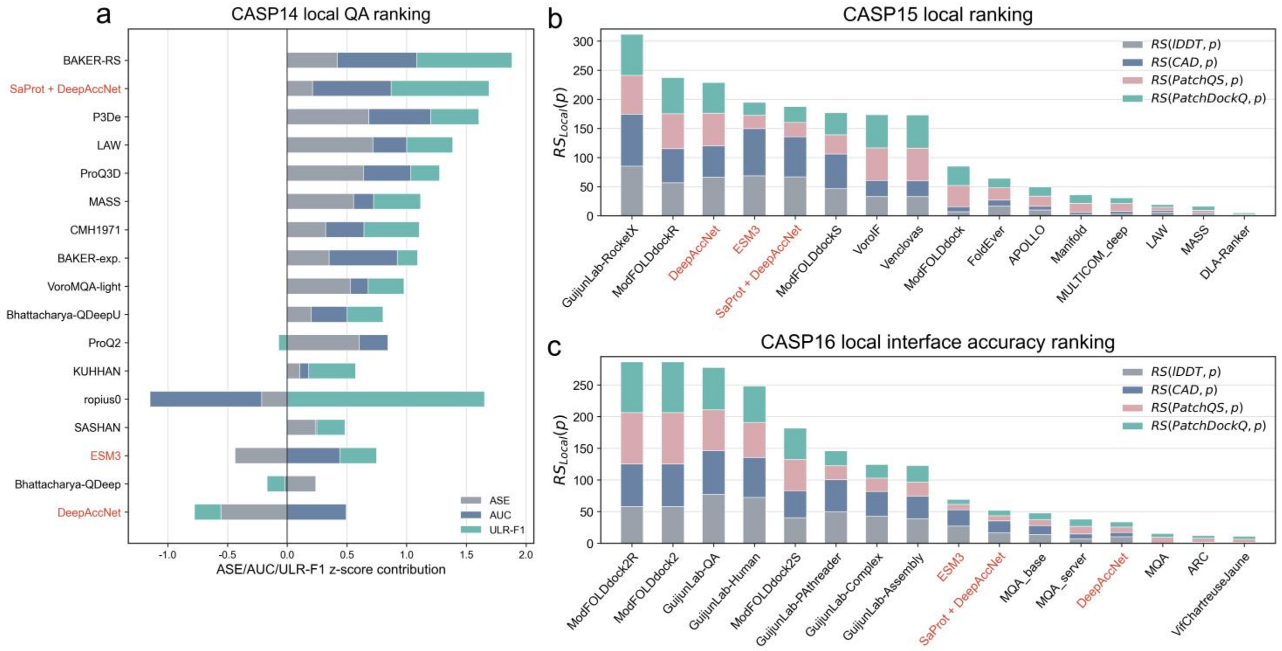


**Supplementary Figure S12. Benchmark comparison across CASP local model quality and interface accuracy assessment tasks.** (a) CASP14 local QA ranking based on the z-score contributions of ASE, AUC, and ULR-F1. Definitions of the CASP14 evaluation metrics are provided in **Supplementary Note S1**, and the corresponding numerical results are reported in **Supplementary Table S13**. (b) CASP15 local interface accuracy ranking based on the summed RS1 scores derived from lDDT, CAD-score, Patch QS-score, and Patch DockQ-score. (c) CASP16 local interface accuracy ranking based on the corresponding RS1 scores for the four evaluation measures.

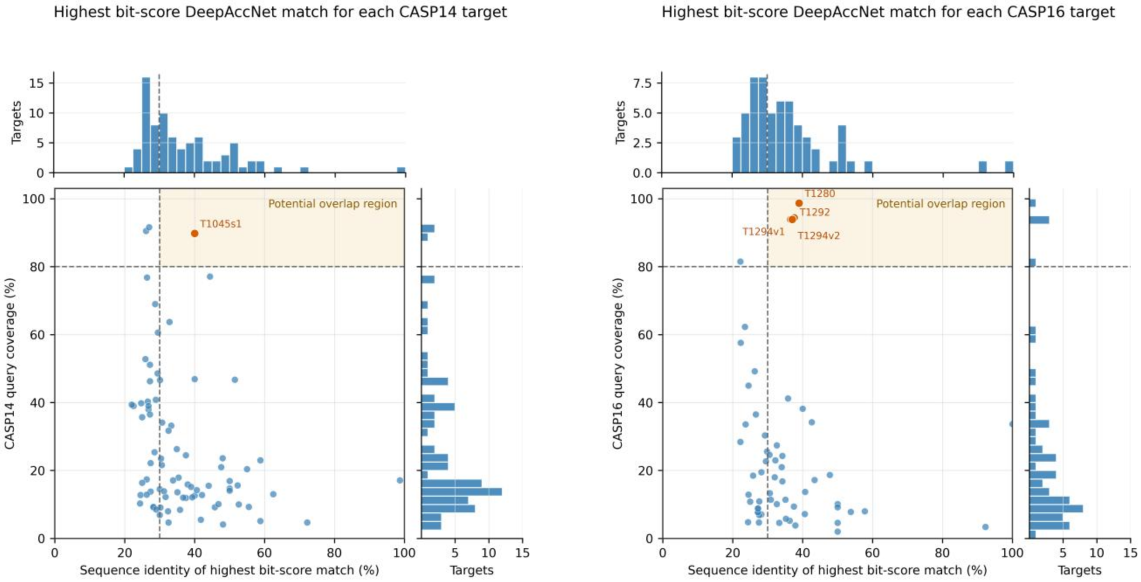



**Supplementary Figure S13. Sequence similarity between the DeepAccNet training set and the CASP14 and CASP16 monomeric test targets.** For each CASP target, the DeepAccNet training sequence producing the highest alignment bit score was retained. Each point represents one CASP target; the x-axis shows the sequence identity of its highest-scoring match, and the y-axis shows the alignment coverage of the CASP query sequence. Dashed lines indicate thresholds of 30% sequence identity and 80% query coverage, with the shaded area denoting the potential sequence-overlap region. In CASP14, T1045s1 was the only target located within this region and was excluded from subsequent analyses. For CASP16, targets passing the same redundancy-screening criterion were further filtered to remove identical full-length target sequences, yielding the final unique-sequence test set. The marginal histograms show the distributions of sequence identity and query coverage across all evaluated CASP targets.

### Supplementary Note S1. Definition of the official CASP14 local QA evaluation metrics

#### Residue-level reference quality.

For each residue i, the reference local quality score $q_i$ was converted from the corresponding LGA distance error $d_i$, where $d_i$ represents the structural deviation of residue i from its reference position. This transformation maps residue-level structural errors to a bounded quality score between 0 and 1, with higher values indicating higher local structural accuracy.

$$q_i = \frac{1}{1 + (\frac{d_i}{5})^2} \tag{S1}$$

#### Accuracy self-estimate.

The accuracy self-estimate (ASE) measures the agreement between the predicted residue-level quality $p_i$ and the corresponding reference quality $q_i$. Here, L is the number of evaluated residues in a candidate model. The mean absolute difference between the predicted and reference scores is subtracted from 1 and multiplied by 100, such that higher ASE values indicate closer agreement.

$$ASE_{(decoy)} = 100(1 - \frac{1}{L}\sum_{i=1}^{L} |p_i - q_i|) \tag{S2}$$

#### Unreliable local region identification.

Residues with LGA distance errors greater than 3.8 Å were treated as inaccurate residues. Contiguous inaccurate residues formed unreliable local regions. Here, TP is the number of matched regions, and $N_{true}$ and $N_{pred}$ are the numbers of reference and predicted regions.

$$F1 = \frac{2TP}{N_{true} + N_{pred}} \tag{S3}$$

ROC AUC was additionally used to evaluate inaccurate-residue discrimination. Official error estimates were used directly as badness scores, whereas $-p_i$ was used for methods that directly predicted residue-level quality.

#### Evaluation-unit z-score.

For each evaluation unit e, ASE, AUC, and ULR-F1 were standardized across groups. Z-scores below −2 were truncated to −2.

$$z_x(g, e) = max(-2, \frac{x(g, e) - \mu_{e,x}}{\sigma_{e,x}}) \qquad x \in \{ASE, AUC, ULR - F1\} \tag{S4}$$

#### CASP14 aggregate score.

The final CASP14 local QA score was calculated as the sum of the mean evaluation-unit z-scores of ASE, AUC, and ULR-F1.

$$Score_{(CASP14)}(g) = \bar{z}_{ASE}(g) + \bar{z}_{AUC}(g) + \bar{z}_{ULR-F1}(g) \tag{S5}$$
